# Proteome-wide analysis reveals host responses to SpnA-mediated streptococcal pathogenesis

**DOI:** 10.64898/2026.12.28.777070

**Authors:** Silvia Panella, Ariane Neumann, Elizabete Ertmane, Inga-Maria Frick, Lars Björck, Lotta Happonen

## Abstract

*Streptococcus pyogenes* is a major human pathogen responsible for a wide spectrum of diseases, ranging from mild infections to life-threatening conditions. To evade host immune defenses, *S. pyogenes* expresses several virulence factors, including streptococcal nuclease A (SpnA), which is known for its ability to degrade neutrophil extracellular traps (NETs). Although the nuclease activity and structure of SpnA have been characterized, its interactions with cellular host proteins and their contribution to streptococcal pathogenesis remain poorly understood. Here, we investigated the SpnA - host cell interactome and its role in the response and bacterial persistence during infection. To address this, we combined affinity-pulldown mass spectrometry with quantitative proteomics, cellular infection assays and NF-κB reporter assays. We identified distinct SpnA core and N-terminus specific interactomes, including host proteins involved in immune defense, intracellular trafficking and cellular stress responses. Using an infection model with THP-1-derived macrophages, we demonstrated that *S. pyogenes* remains viable intracellularly for at least 24 h, with SpnA partially contributing to bacterial persistence. Proteome-wide analysis further revealed extensive remodeling of the macrophage proteome during infection, with SpnA-associated effects predominantly observed during the early host response. Finally, SpnA induced MyD88-dependent NF-κB activation, establishing a functional link between SpnA and host inflammatory signaling. Together, our findings reveal previously unrecognized functions of SpnA, extending its established role in extracellular immune evasion to intracellular bacterial persistence and modulation of host cellular responses during *S. pyogenes* infection.

## Introduction

Monocytes and macrophages are pivotal components of the innate immune system and represent one of the first cellular defenses against invading bacterial pathogens. Circulating monocytes are rapidly recruited to infected tissues, where they differentiate into macrophages and contribute to the local immune response (1). These cells recognize conserved structures on microbes through pattern recognition receptors (PRRs), including Toll-like receptors (TLRs), which activate signaling pathways, such as the nuclear factor kappa B (NF-κB) signaling cascade, and promote the production of pro-inflammatory cytokines together with phagocytic activity (2). Internalized bacteria are subsequently degraded within acidified phagolysosomes containing hydrolytic enzymes (3, 4), while activated macrophages release inflammatory mediators that coordinate immune responses.

Consistent with this, THP-1 derived macrophages have been reported to respond strongly to bacteria through the production of cytokines including tumor necrosis factor alpha (TNF-α), and the interleukins IL-1β, IL-6, and IL-12 (5). One important bacterial species is *Streptococcus pyogenes* - a Gram-positive bacterium responsible for a broad spectrum of human diseases. These range from mild, self-limiting infections such as pharyngitis, impetigo, and tonsillitis to severe, life-threatening diseases including necrotizing fasciitis and streptococcal toxic shock syndrome (6). Globally, *S. pyogenes* represents a major public health problem, affecting approximately 800 million people annually, causing an estimated of 1.78 million severe cases and 500 000 deaths, out of which 300 000 are attributed to post-infectious sequelae (7, 8).

During *S. pyogenes* infections, macrophages are involved not only in bacterial recognition but also in the initiation of inflammatory signaling pathways (9, 10). One pivotal pathway is the activation of the NOD-, LRR-, and pyrin domain-containing protein 3 (NLRP3) inflammasome. Streptococcal components such as lipoteichoic acid provide the priming signal, whereas the toxins streptolysin O (SLO) and streptolysin S (SLS) trigger IL-1β release and pyroptotic cell death. Pore formation by SLO seems to be essential for inflammasome activation (11). *S. pyogenes* has, moreover, been shown to target additional intracellular pathways. The combined activity of SLO and NAD⁺ glycohydrolase has been described to induce fragmentation of the Golgi apparatus, leading to impaired host secretory pathways and reduced chemokine production (12). Despite these host defense mechanisms, *S. pyogenes* is not always properly eliminated and may persist within different host cell niches (13–17) and has intriguingly been described to be able to use macrophages as a Trojan horse to be transported to distant sites within the host (18).

The pathogenesis of *S. pyogenes* reflects a complex interplay between host defenses and bacterial virulence factors (19–23). These include surface-associated and secreted proteins that facilitate colonization, dissemination, immune evasion, and development of resistance mechanisms (6, 24). Among these, the family of M-proteins is a major virulence factor essential for bacterial survival. Through interactions with complement system inhibitors such as C4b-binding protein (C4BP), the M protein and the streptococcal protein H attenuate activation of the classical complement pathway, thereby protecting *S. pyogenes* from phagocytosis (25–27). In addition to the family of M proteins and protein H, *S. pyogenes* produces a plethora of other virulence factors. One of these is the *S. pyogenes* nuclease A, SpnA. Whereas SpnA was originally ascribed a function in the degradation of neutrophil extracellular traps (NETs) (28), we have recently described two new immune evasions mechanisms for SpnA, including its recruitment of the secreted IgG-degrading enzyme IdeS to the streptococcal surface, hence enhancing IgG-cleavage and resistance to phagocytic killing (29), and its targeting of the complement system membrane attack complex (MAC) assembly intermediate C5b67, preventing MAC-mediated cell lysis (30)

Despite these recent additions to our understanding of SpnA-mediated streptococcal host immune evasion, the host cellular responses to SpnA-mediated streptococcal pathogenesis remain poorly characterized. Here, we use affinity-pulldown mass spectrometry (AP-MS) to describe the SpnA monocyte THP-1 interactome, and proteome-wide data independent acquisition mass spectrometry (DIA-MS) to elucidate the streptococcal adaptation and host cell response to *S. pyogenes* infections. We demonstrate that *S. pyogenes* can persist and replicate within THP-1 derived macrophages, adding to our knowledge on mechanism which might allow for *S. pyogenes* to use macrophages to be transported to distant sites in the host. We further demonstrate an SpnA-driven activation of host signaling pathways, complementing our understanding of SpnA-mediated streptococcal pathogenesis.

## Materials and methods

### Proteins

Cloning, expression, and purification of recombinant, affinity-tagged (Tobacco Etch Virus (TEV)-6xHis-hemagglutinin (HA)-StrepII) wt SpnA (Uniprot ID: Q9A0J7, Addgene ID: 260161), ΔNSpnAC729S (Addgene ID: 260160) and superfolder GFP (sfGFP) were performed as previously described (19, 30) at the Lund Protein Production Platform (LP3). For the NF-κB assays, the affinity-tag was removed with Tobacco Etch Virus (TEV) protease cleavage.

### Bacterial strains

Four different *S. pyogenes* strains were used. AP1 (M1 serotype, 40/58; *covS* truncated), was obtained from the WHO Collaborating Centre for Reference and Research on Streptococci (Prague, Czech Republic). BMJ71 lacks the *mga* virulence regulon, resulting in the loss of major virulence factors, including M1 protein, protein H, streptococcal inhibitor of complement (SIC), and C5a peptidase (31). BMJ71ΔSpnA is an isogenic mutant of BMJ71 (29). AP1ΔSpnA is an isogenic mutant of AP1, generated by targeted deletion of spnA. A *spnA* knockout mutant was generated by replacing the spnA gene (locus tag Spy_0747) with the chloramphenicol acetyltransferase (CAT) gene cloned in the pSE1 plasmid, as described for BMJ71ΔSpnA (29).

### Bacterial growth conditions

Bacterial strains were inoculated into 8 ml of THY medium and incubated overnight at 37 °C 5% CO₂. The cultures were diluted at 1:20 by transferring overnight culture into fresh THY medium. The colony-forming units (CFU/ml) were determined on TH plates.

### Cell lines and cell culture

THP-1 cells (ATCC® TIB-202™) and THP-1 XBlue***™*** CD14+ (Invivogen) were cultured in RPMI 1640 medium, supplemented with 10% fetal bovine serum (FBS) and 1% antibiotic-antimycotic solution (streptomycin and penicillin) (all Thermo Fisher). For infection assays, THP-1 monocytes were differentiated into macrophages with 6 ng/ml phorbol 12-myristate 13-acetate (PMA) in RPMI supplemented with 10% FBS and 1% antibiotic-antimycotic solution and incubated for 48 h at 37 °C with 5% CO₂, after which PMA was removed. The cells were washed with 1x PBS pH 7.4 (137 mM NaCl, 2.7 mM KCl, 10 mM Na₂HPO₄, 1.8 mM KH₂PO₄) and allowed to recover for 24 h in fresh RPMI medium supplemented with 10% FBS and 1% antibiotic-antimycotic solution prior to infection assays.

### Cellular infection assays

Overnight *S. pyogenes* cultures were diluted in fresh THY medium and incubated for 4 h at 37 °C, 5% CO₂. Bacterial cultures were centrifuged (300 g, 10 min) to collect the cells, washed twice with PBS and resuspended to a final concentration of 2 × 10⁷ CFU/ml, corresponding to a multiplicity of infection (MOI) of 20. Bacterial suspension (500 µl) was added to THP-1 macrophages to start infection. Plates were centrifuged at 300 g, 5 min to enhance bacteria-cell contact, and incubated at 37 °C, 5% CO₂. After 2 h, gentamicin (100 µg/ml) was added to kill extracellular bacteria. The cells were washed twice with PBS to remove the killed extracellular bacteria. The infection was then allowed to proceed for an additional 1 h (time point 0) and subsequently for a further 22 h (time point 24 h), depending on the experimental condition. To harvest the infected cells, 200 µl of trypsin was added to each well followed by incubation at 37 °C, 5 min. THP-1 cells were lysed using 1 ml of 0.05% Triton X-100 in PBS, followed by pipetting to ensure complete lysis. The infected cell lysates were collected and stored at -80 °C for subsequent global proteomic profiling by mass spectrometry.

### Affinity-pulldown experiments

A 50% slurry of Strep-Tactin Sepharose (IBA Lifesciences) was washed three times with 1 x PBS containing 5 mM MgSO₄ and 1 mM CaCl₂ (named here after PBS with Mg/Ca), followed by coupling the beads with 100 µg of affinity-tagged bait protein; sfGFP (negative control), wt SpnA or ΔNSpnAC729S. The samples were incubated at 37 °C, 60 min, 500 rpm, followed by two washes with PBS with Mg/Ca. THP-1 cells (1 × 10⁶ cells/ml) were lysed in a customized lysis buffer (adapted from Reed *et al.* 2024(32)) containing 10 mM HEPES pH 7.4, 0.5% Triton X-100, 137 mM NaCl, 2 mM CaCl₂, 3 mM KCl, 2 mM MgSO₄, and 1.2 mM NaH₂PO₄. Subsequently, 1 ml of cell lysate was added to the protein coupled beads, followed by incubation at 37 °C, 60 min, 800 rpm. The samples were loaded onto Bio-Spin Chromatography Columns (BioRad) and washed with 8 ml of PBS with Mg/Ca. Proteins were eluted using 180 μl 1x PBS with Mg/Ca and 5 mM biotin, pH 7.4.

### In-solution digestion of affinity-pulldown samples

The eluted proteins were precipitated using trichloroacetic acid (TCA) at a final concentration of 25% (v/v), washed twice with acetone, dried and denatured in 50 µl of 8 M urea with 100 mM ammonium bicarbonate, followed by reduction with 1% (v/v) 500 mM tris (2-carboxyethyl) phosphine (TCEP) in LC-grade water at 37 °C, 60 min, 1000 rpm. Cysteine residues were alkylated by adding 1 μl of 500 mM 2-iodoacetamide in LC-grade water and subsequent incubation at room temperature for 30 min. The samples were diluted with 250 µl of 100 mM ammonium bicarbonate, reducing the urea concentration to <2 M. Trypsin digestion was performed adding 2 μl of 0.5 μg/μl trypsin (Sequencing Grade Modified, Promega) to the samples and incubated at 37 °C, 1000 rpm overnight. The digestion was quenched through acidification with 10% formic acid (FA) to a final pH of ∼ 3.

### In-solution digestion of *S. pyogenes* infected THP-1 cells

Infected cells stored at -80 °C were thawed on ice and resuspended 1:1 in lysis buffer (see above) prior to sonication using the Bioruptor Plus (Diagenode) with the following parameters: 20 cycles: 30 sec on and 30 sec off, at 4 °C. Proteins were precipitated at -20 °C with 25% TCA, centrifuged, and washed twice with acetone. The precipitated proteins were denatured, alkylated, and trypsin digested as described above.

### Reverse phase C18 peptide clean-up

Digested samples were cleaned using C18 Microspin SpinColumns (Harvard Apparatus), according to the manufacturer’s recommendations. Eluates were dried in a speedvac. Peptides from the affinity-pulldown experiments were reconstituted in 10 μl of buffer A (0.2% formic acid, 2% acetonitrile) and quantified using a NanoDrop spectrophotometer (DeNovix) before proceeding directly to data dependent acquisition (DDA) liquid-chromatography tandem mass spectrometry (LC-MS/MS) analysis. Peptides derived from infected cell lysates underwent an additional SP3 bead-based clean-up step using Sera-Mag SpeedBeads (Sigma-Aldrich) prior to sample loading onto Evosep tips.

### Evotip Pure sample immobilization

C18 Evotip Pure (Evosep, EV2011) tips were prepared according to the manufacturer’s instructions. Peptide samples, adjusted to a concentration of 1 µg in 20 µl of 0.1% formic acid in MS-grade water, were loaded onto the tips before proceeding to data independent acquisition (DIA) liquid-chromatography tandem mass spectrometry (LC-MS/MS) analysis..

### Liquid chromatography tandem mass spectrometry (LC-MS/MS)

Peptides from affinity-pulldown experiments were analyzed using an Exploris 480 Orbitrap mass spectrometer coupled to a Neo Vanquish liquid chromatography system (both Thermo Scientific) and the data acquired in DDA mode. The peptides were loaded and concentrated on an Acclaim PepMap 100 C18 precolumn (75 μm × 2 cm,) and then separated on an Acclaim PepMap RSLC column (75 μm × 25 cm, nanoViper C18, 2 μm, 100 A) (both columns Thermo Scientific), at a column temperature of 45 °C and a maximum pressure of 900 bar. A non-linear gradient of 80% acetonitrile in aqueous 0.1% formic acid was run for 60 min, with 5%-25% for 50 min, 25-32% for 6 min and 32-45 % for 4 min. One full MS scan (resolution 120,000; mass range of 375-1500*m*/*z*) was followed by MS/MS scans (resolution 15,000) with a 3 s cycle time. Precursors with a charge state of 2 to 8 were included. The precursor ions were isolated with 1.3*m*/*z* isolation window and fragmented using higher-energy collisional-induced dissociation (HCD) at normalized collision energies (NCE) of 21, 26, 31. The dynamic exclusion was set to 45 s.

Peptides from infected THP-1 samples were analyzed on a timsTOF HT (Bruker Daltonics) mass spectrometer using a 30 SPD method (Evosep Biosystems) connected to PepSep MAX C18 15cm x 150μm, 1.5μm column (Bruker Daltonics), using the diaPASEF method, combining DIA with parallel accumulation-serial fragmentation (PASEF).

### Data analysis of affinity-pulldown samples

Raw mass spectrometry data from affinity-pulldown assays were analyzed using Proteome Discoverer (PD v2.5.0.400). Protein identification was performed against the reviewed human UniProt database (UP000005640), supplemented with the sfGFP protein sequence and SpnA (Q9A0J7), resulting in a total of 20 408 unique sequences. Default search parameters were applied, including fully tryptic digestion with up to two missed cleavages, a peptide length range of 6-144 amino acids, and a fragment mass tolerance of 0.02 Da. Carbamidomethylation (C) and oxidation (M) were set as static modifications, while protein N-terminal acetylation was set as a variable modification. Protein and peptide identifications were filtered at a 1% false discovery rate (FDR), and only proteins identified with at least two peptides, including at least one unique peptide, were retained for analysis. All keratins were excluded from further analysis. During processing in Perseus (v2.0.11.0), protein abundance intensities were Log2 transformed and median normalized. Only proteins with at least three valid values in at least one experimental group were kept for further analysis. Missing values were imputed from a normal distribution (width 0.3, down shift 1.8). Volcano plot analysis was performed in Perseus using an FDR of 0.05 and an S0 of 1, with comparisons made between all SpnA batches and the GFP control. The final data were visualized using GraphPad Prism (v10.4.1).

For filtering the AP-MS data against the CRAPome database (33) included contaminants, relevant contaminants were extracted using the following criteria: cell/tissue type: PBMC or Jurkat; subcellular fraction: total cell lysate; epitope-tag: Strep-HA; affinity-support: agarose, yielding a list of 484 possible contaminants (see **Supplemental Table 1**).

Functional enrichment analysis of the SpnA host interactomes was performed using Metascape (https://metascape.org/). The identified core and N-terminal-specific interactors were analyzed to identify enriched biological processes and pathways. Enrichment analysis was performed with a minimum overlap of 3, a p-value cutoff of 0.01 and a minimum enrichment factor of 1.5.

### Data analysis of infected THP-1 cells

For infection assay samples, raw MS data were analyzed using Spectronaut (v18.4.231017.55695) (Biognosys AG, Schlieren, Switzerland). Protein identification was performed against the reviewed human UniProt reference proteome (UP000005640; 20 406 entries) and the reviewed and non-reviewed *S. pyogenes* serotype M1 reference proteome (UP000000750), supplemented with Protein H (Uniprot ID P50470), with a total of 1691 unique sequences. Default search parameters were applied, including fully tryptic digestion (up to two missed cleavages), carbamidomethylation (C) and oxidation (M) set as static modifications, while protein N-terminal acetylation was set as a variable modification at an FDR of 1%. Proteins identified by two or more peptides were included for further analysis. All keratins were excluded from further analysis. During data analysis in Perseus (v2.1.6.0), protein abundance intensities were Log2 transformed and median normalized. Only proteins with at least three valid values in at least one experimental group were kept for further analysis. Missing values were imputed from a normal distribution (width 0.3, down shift 1.8). The data was visualized in GraphPad Prism (v10.4.1).

### Endotoxin removal

Endotoxin removal from recombinant, TEV-cleaved SpnA was carried out using high-capacity endotoxin removal spin columns (Pierce) according to the manufacturer’s protocol.

### NF-κB activation in THP-1 XBlue CD14+ cells

THP-1 XBlue CD14+ cells and MyD88 knockout XBlue cells were resuspended in RPMI medium supplemented with 10% FBS at a density of 2 × 10⁶ cells/ml and seeded into 96-well plates at 100 µl per well. *S. pyogenes* strains AP1, AP1ΔSpnA, BMJ71, and BMJ71ΔSpnA were cultured overnight and adjusted to 2 × 10⁷ CFU/ml based on spectrophotometric readings. Cells were stimulated with 10 µl of bacteria from each *S. pyogenes* strains, LPS-free full-length purified untagged wt SpnA, ΔNSpnAC729S, and bovine serum albumin (BSA) as a negative control; all at 10 µg/ml. After 18 h of stimulation, 20 µl of supernatant from each well was transferred to a new 96-well plate containing 180 µl of QUANTI-Blue™ solution. Plates were incubated at 37 °C, 5% CO₂ for 4 h, and colorimetric changes were measured at 600 nm using a microplate reader. Both cell lines were separately exposed to varying concentrations of LPS (1, 10, 100, and 150 ng/ml) for data normalization.

### Statistical analysis

Experiments were performed using independent replicates as indicated in the corresponding figure legends. Statistical analyses were performed using GraphPad Prism (v10.4.1), unless otherwise stated. Data are presented as mean ± SD, and statistical significance was defined as p < 0.05.

For the cellular infection experiments, Log2-transformed bacterial protein quantities present at least twice in at least one group were compared across strains and infection time points using a mixed-effects model fitted by restricted maximum likelihood (REML), with individual proteins matched across conditions. A mixed-effects model was used to account for the matched structure of the proteomic data while retaining proteins with missing measurements across experimental conditions. Šídák’s multiple-comparisons test was applied to predefined comparisons between 3 h and 24 h within each strain and between the corresponding wt and SpnA-deficient strains at 24 h. Statistical significance was defined as p < 0.05.

Intracellular bacterial survival was assessed using four independent biological replicates for each strain and time point. Each biological replicate originated from an independently grown bacterial culture and an independent infection, and CFU measurements were performed in technical triplicate. Technical replicates were averaged to obtain one value for each biological replicate prior to statistical analysis. Differences in intracellular bacterial recovery were analyzed by ordinary two-way ANOVA, considering bacterial strain and infection time as experimental factors, followed by Šídák’s multiple-comparisons test for predefined comparisons. These included comparisons between 3 and 24 h within each strain and comparisons between the corresponding wt and SpnA-deficient strains at 24 h. Statistical significance was defined as p < 0.05.

Downstream analysis of the infected-THP-1 proteome was performed in R (v4.5.3) on the Log2 protein group quantity matrix (1847 proteins). Proteins that varied across the groups were identified by a per-protein one-way ANOVA (1279 of 1847 at q < 0.1), z-scored, and grouped into clusters by hierarchical clustering (Ward’s method on Euclidean distances); the number of clusters was chosen from elbow, silhouette, and dendrogram diagnostics. SpnA-responsive host proteins were defined by comparing AP1ΔSpnA with AP1 within each time point (Welch two-sample t-test on the full proteome). All p-values were Benjamini-Hochberg-corrected, and significance was set at q < 0.1.

NF-κB activation following stimulation with *S. pyogenes* strains was assessed using three independent biological replicates, each measured in three technical triplicates. Technical replicates were averaged prior to statistical analysis. Differences between cell lines and bacterial treatments were analyzed using two-way ANOVA followed by Holm-Šídák’s multiple-comparisons test. Recombinant SpnA stimulation assays were performed using three biological replicates with three technical replicates per condition. NF-κB activation was normalized to the response induced by 100 ng/ml LPS (as according to the equation below). For the LPS dose-response assays, three independent biological replicates were performed, each measured in six technical replicates. Technical replicates were averaged to obtain one value per biological replicate. Statistical significance was defined as p < 0.05.

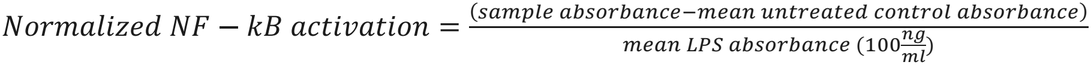

## Results

### AP-MS identifies SpnA core and N-terminus specific host interactomes

SpnA is a cell wall-anchored DNase with a key role in bacterial immune evasion (28, 30, 34–36). Whereas current data describe the structure, function and host plasma interactome of SpnA, and blood bactericidal assays and infection models have demonstrated its contribution to streptococcal pathogenesis, its interactions with host cellular proteins and the host cell response during SpnA-mediated *S. pyogenes* infection remain poorly understood. To address this gap, we investigated SpnA binding partners in human THP-1 monocytes using AP-MS. This approach enabled the identification of previously unrecognized host proteins interacting with SpnA, expanding our understanding of *S. pyogenes*-host interplay.

In line with data by Chalmers *et al.* suggesting that SpnA-mediated virulence cannot be fully explained by its C-terminal nuclease activity alone and that additional functions may reside in the N-terminal domain (35), we investigated the THP-1 interactome of two different SpnA variants; the full-length wild-type (wt) SpnA and an N-terminal deletion mutant lacking the first 98 residues and the sole cysteine mutated into a serine, ΔNSpnAC729S (30). Both constructs were expressed with a C-terminal affinity tag (30). Superfolder GFP (sfGFP) was included as a negative control to filter for non-specific interactions (20). For wt SpnA, we identified 321 high-confidence interactors when filtered against sfGFP (**Figure 1A**), and 182 for the N-terminal deletion mutant ΔNSpnAC729S (**Figure 1B**). These data (significant interactors) were filtered against relevant contaminants identified in the CRAPome database (33) (**Figure 1C, Supplemental Table 1**). Whereas CRAPome is more frequently used to filter out contaminants in host intraspecies interactome mapping approaches, we applied it here to our interspecies interactomes, yielding a SpnA core interactome of 102 proteins shared between both constructs, and SpnA N-terminus specific interactome of 104 proteins (**Figure 1C**).

**Figure 1.**
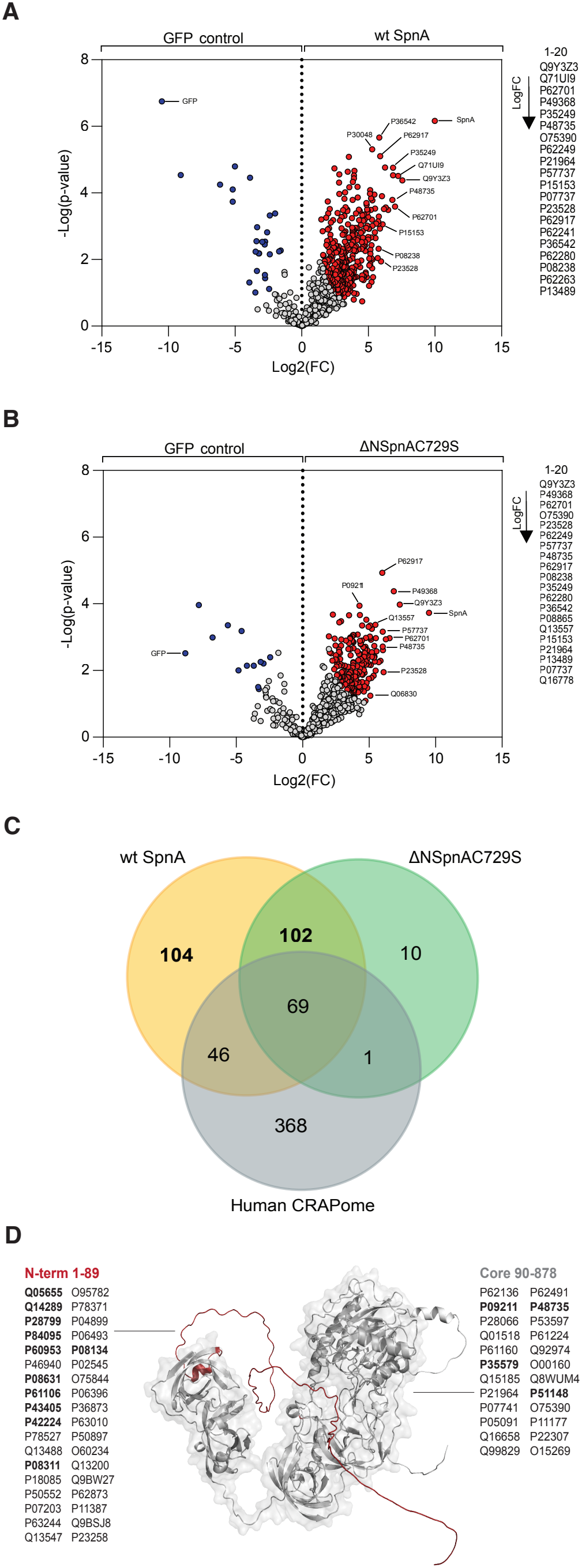
SpnA specifically interacts with host proteins involved in immune evasion. **A)** Volcano plot analysis of wt SpnA, and **B)** Volcano plot analysis of ΔNSpnAC729S. In panels **A)** and **B)** the SpnA AP-MS data were filtered against sfGFP using a Log2-fold enrichment of > 1 with a *P* value of 0.05 using the Student’s *t* test. The red dots represent high-confidence interactors associated with SpnA, the blue dots high-confidence proteins associated with the negative control, and the grey dots proteins that did not pass the above-mentioned filtering criteria. For SpnA, the 20 most abundant proteins by Log2 fold change (FC) are listed in descending order. **C)** Venn diagram of the SpnA-associated high-confidence interactors from panels **A)** (yellow circle) and **B)** (green circle) and the overlap with common contaminants in the CRAPome database (grey circle). The Venn diagram was generated using the online Venn Diagram tool (https://bioinformatics.psb.ugent.be/webtools/Venn/). **D)** SpnA (AlphaFold ID: AF-Q9A0J7-F1) summarizing the proposed interaction sites of selected host proteins based on the comparative interactome and Metascape analyses (**Supplemental Figure 1A-B**). Thirty-six proteins selected from the wt SpnA-specific interactome are shown adjacent to the N-terminal region of SpnA (red), whereas 24 proteins selected from the shared core interactome are shown adjacent to the remaining region of the protein (grey). Key proteins discussed in the Results are highlighted in **bold**.

To elucidate the biological function of the SpnA core and N-terminus specific interactors, we performed Metascape analysis (37). This analysis revealed distinct pathways associated between the two interactomes, with the N-terminal interactome showing significant enrichment for VEGFA/VEGFR2 signaling, carboxylic acid metabolic process, neutrophil degranulation, cellular responses to stress, regulation of actin cytoskeleton organization, Fcγ receptor-mediated phagocytosis, EGF/EGFR signaling, and Rho GTPase signaling (**Supplemental Figure 1A**). The core domain interactome is dominated by actin filament-based processes, VEGFA/VEGFR2 signaling, carboxylic acid metabolic process, neutrophil degranulation, endocytosis, response to oxidative stress, and carbohydrate metabolic processes (**Supplemental Figure 1B**).

To further dissect the function of the host interactomes and generate a deeper insight of selected proteins, we focused on proteins with direct functional relevance to innate immune defense against *S. pyogenes*. Among the most interesting interactors of the N-terminal domain in relation to bacterial pathogenesis were proteins associated with the Gene Ontology (GO) terms defense response to bacterium and Fcγ receptor signaling, including the immune kinases PKCδ (Q05655), SYK (P43405), and HCK (P08631), alongside with the Rho GTPases CDC42 (P60953), RhoG (P84095), and RhoC (P08134), consistent with the enrichment of actin cytoskeleton organization and Rho GTPase signaling pathways (**Supplemental Figure 1C and Supplemental Table 2**). Cathepsin G (P08311), a neutrophil granule protease and NET-associated component (38) with broad-spectrum bactericidal activity against Gram-positive bacteria, progranulin (GRN, P28799), an immunoregulatory protein involved in innate immune responses during bacterial infection (39), and RAB14 (P61106), a Rab GTPase promoting lysosomal acidification and intracellular pathogen clearance (40) were also identified. STAT1 (P42224) and PTK2B (Q14289) were additionally found among the N-terminal interactors, both linked to interferon and cytokine signaling. PD1A6 (Q15084) an ER-resident regulator of the unfolded protein response and PERK signaling (41). Interestingly, it is known that *S. pyogenes* exploits this ER-stress pathway through SLO and SLS to increase host asparagine production, supporting bacterial growth and metabolic adaptation (42).

Among the most relevant interactors of the SpnA core domains were MYH9 (P35579), previously identified as a host interaction partner of the *S. pyogenes* surface (22), was detected together with GSTP1 (P09211) and IDH2 (P48735), key regulators of glutathione-dependent cellular redox homeostasis, a pathway exploited by *S. pyogenes* to promote bacterial growth and innate immune evasion (43). RAB5C (P51148), a Rab GTPase regulating early endosomal trafficking and phagosome maturation (44), was also identified among the core domain interactors. PPP1CA (P62136), previously linked to intracellular survival of *Streptococcus pneumoniae* through modulation of host PP1 activity, was additionally identified (45) (**Supplemental Figure 1D and Supplemental Table 3**).

### Intracellular survival of *S. pyogenes* and progressive upregulation of the bacterial proteome during infection

To assess the potential of *S. pyogenes* to persist within host cells, THP-1 derived macrophages were infected with four distinct bacterial strains: AP1, AP1ΔSpnA, BMJ71, and BMJ71ΔSpnA and their proteomic profiles were assessed at 3 h and 24 h post infection. Whereas the BMJ71ΔSpnA strain has been described before (29), the AP1ΔSpnA is described in this study. We demonstrate here that SpnA is absent in AP1ΔSpnA (**Supplemental Figure 2A, D**), and have previously confirmed that SpnA is expressed in BMJ71 and absent in the BMJ71ΔSpnA mutant strain (29) (**Supplemental Figure 2B, D**). Additionally, a direct comparison of AP1 and BMJ71 proteomes revealed a clear difference in the expression of *mga* regulon-encoded virulence factors, including protein H, M1 protein, C5a peptidase and the streptococcal inhibitor of complement (SIC), which are all expressed by AP1 but absent in BMJ71 (**Supplemental Figure 2C**). These proteins are important mediators of *S. pyogenes* immune evasion and host-pathogen interactions (20, 46–48), and their significant differential expression between strains is an important baseline for interpreting subsequent data.

In total, 1008 bacterial proteins, quantified by two or more unique peptides, were included in our analysis across all four strains, representing an approximate 60% coverage of the *S. pyogenes* M1 reference proteome. We compared upregulated streptococcal proteins across the samples within each strain at 3 h (time point zero after eliminating extracellular bacteria with gentamycin) and at 24 h post-infection (**Figure 2**). For AP1, 683 bacterial proteins were significantly upregulated at 24 h post infection compared to 3 h post infection (**Figure 2A**). SpnA was detected among the upregulated proteins but did not reach the significance threshold, in line with its characteristically low expression levels (49). The marked increase in significantly upregulated streptococcal proteins from 3 h to 24 h supports, however, previous data that *S. pyogenes* survives within host cells (15–17, 50). Similarly, for AP1ΔSpnA, 602 bacterial proteins were significantly upregulated at 24 h post infection compared to 3 h post infection (**Figure 2B**). This marked increase in bacterial proteins over time further supports that *S. pyogenes* can persist within THP-1 cells over time, even in the absence of SpnA.

**Figure 2.**
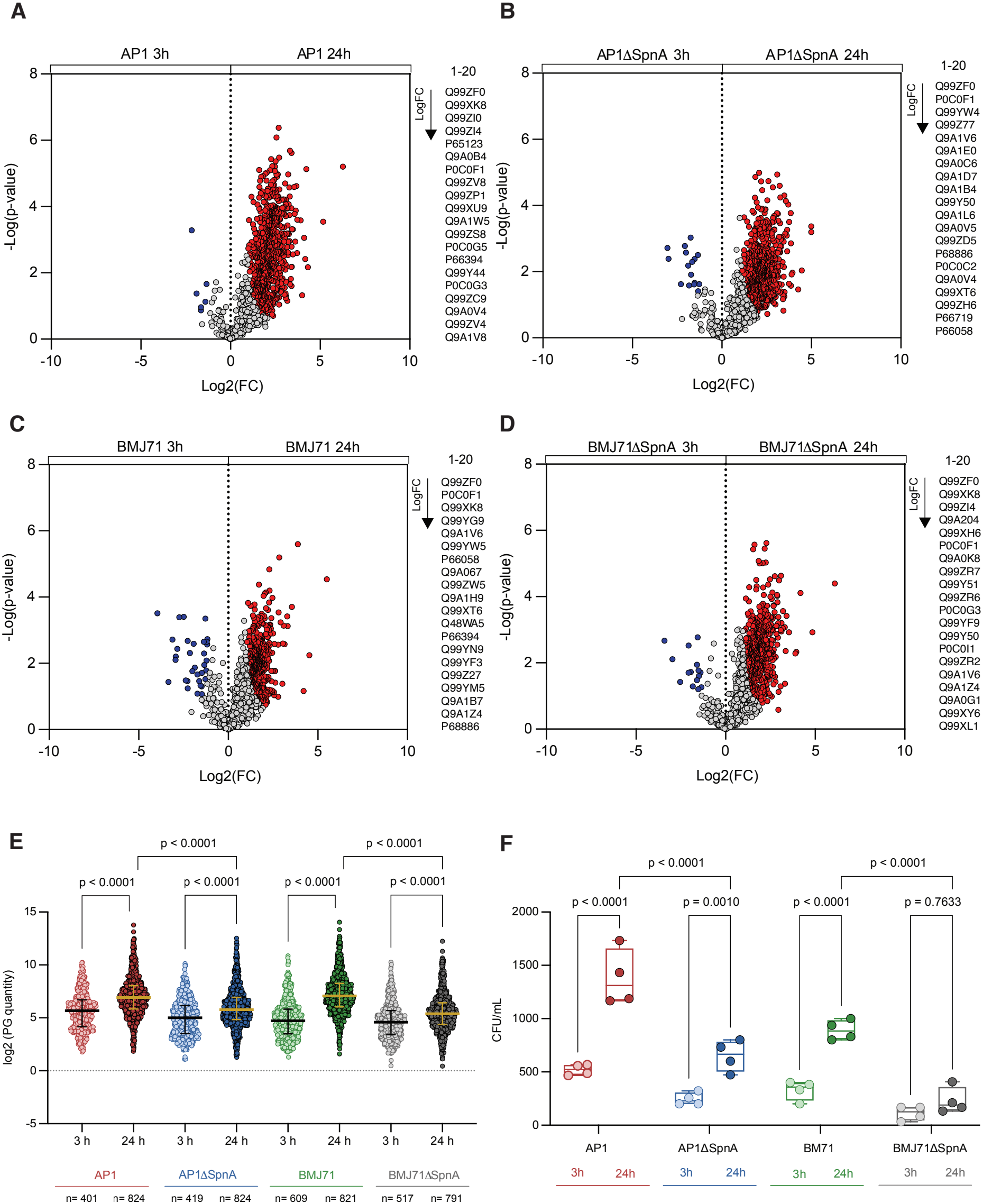
Bacterial adaptation during THP-1 infection. **A)** Volcano plot analysis of AP1 at 3 h compared to 24 h post-infection. **B)** Volcano plot analysis of AP1ΔSpnA at 3 h compared to 24 h post-infection. **C)** Volcano plot analysis of BMJ71 at 3 h compared to 24 h post-infection. **D)** Volcano plot analysis of BMJ71ΔSpnA at 3h compared to 24 h post-infection. In panels **A)** to **D)** the MS data were filtered using a Log2-fold enrichment of > 1 with a *P* value of 0.05 using the Student’s *t* test. The red dots represent proteins with upregulated expression at 24 h, whereas blue dots represent proteins for which the expression is downregulated. Grey dots proteins that did not pass the above-mentioned filtering criteria. For the 24 h timepoint, the 20 most abundant proteins by Log2 fold change (FC) are listed in descending order. **E)** Violin plots of the quantified *S. pyogenes* proteins to 3 h and 24 h post-infection across the different strains, indicating an increased number of proteins identified and an increased proteins abundance at the later timepoint. The plots show the Log₂-transformed protein group (PG) abundance values of intracellular bacterial proteins identified in infected THP-1 macrophages at 3 h and 24 h post-infection. Each dot represents the mean of triplicate measurements, with the median and interquartile range (IQR) indicated. The number of identified protein groups for each condition is indicated below the x-axis. **F)** Boxplots demonstrating the CFU/ml values at 3 h and 24 h post-infection across the different strains. For all strains excluding BMJ71ΔSpnA the CFU values increase over time. Each dot represents one biological replicate (n = 4). Boxes indicate the interquartile range (IQR), the center line represents the median, and whiskers indicate the minimum and maximum values. Statistical significance was determined using ordinary two-way ANOVA with Holm-Šídák multiple comparisons test.

A similar trend was observed for BMJ71, where 421 bacterial proteins were significantly upregulated at 24 h post infection compared to 3 h (**Figure 2C**). Importantly, SpnA was found among the upregulated proteins, whereas protein H and M1 protein were not detected, as expected. For BMJ71ΔSpnA, 500 bacterial proteins were significantly upregulated at 24 h compared to 3 h (**Figure 2D**). This increase occurred despite the absence of both SpnA and the proteins transcribed by the *mga*-regulon, suggesting that additional virulence factors may contribute to driving the infection. As expected, SpnA was not detected in the BMJ71ΔSpnA dataset.

Although the volcano plots provide only an overview of differentially expressed proteins across timepoints and strains, the underlying data yet suggests that *S. pyogenes* not only infects THP-1 derived macrophages but also persists intracellularly, as reflected by the increased number of bacterial proteins detected at 24 h compared to 3 h (**Figure 2**). To further investigate this observation, we analyzed the Log2-transformed label-free quantification (LFQ) values of all identified bacterial proteins across all strains and time points (**Figure 2E**). Across all strains, the number and abundances of bacterial proteins increased significantly from 3 h to 24 h, indicating that bacteria actively produce new proteins during an intracellular THP-1 stage. Notably, both SpnA deletion strains exhibited significantly lower overall protein intensities compared to their respective wt strains (**Figure 2E**), suggesting that SpnA may contribute to sustaining intracellular persistence of *S. pyogenes*.

To complement the proteomic data with a direct measure of bacterial viability, infected THP-1 derived macrophages were lysed at 3 h and 24 h post-infection, and the recovered intracellular bacteria were plated on TH agar for the determination of colony forming units (CFUs). CFU values were detected for all strains at both time points, confirming that *S. pyogenes* remains viable within THP-1 derived macrophages. A significant increase in CFUs from 3 h to 24 h was observed for AP1, AP1ΔSpnA, and BMJ71, but not for BMJ71ΔSpnA (**Figure 2F**). Moreover, both AP1ΔSpnA and BMJ71ΔSpnA showed significantly lower CFU counts as compared to their respective wt strains at 24 h post-infection (**Figure 2F**), further strengthening our conclusion that SpnA has a role in streptococcal intracellular persistence.

### Host proteome remodeling as a response to streptococcal infection

To assess the host proteome response to *S. pyogenes* infection, we analyzed the human proteomic profiles of the THP-1 derived macrophages infected with AP1, AP1ΔSpnA, BMJ71, and BMJ71ΔSpnA from above at 3 h and 24 h. In our dataset, we quantified a total of 1947 human proteins with more than one unique peptide. For AP1 infected cells, the number of statistically significant human proteins associated with a given timepoint increased from 5 to 235 during the experiment (**Figure 3A**), for AP1ΔSpnA from 135 to 241 (**Figure 3B**), for BMJ71 from 154 to 62 (**Figure 3C**), and lastly, for BMJ71ΔSpnA from 84 to 200 (**Figure 3D**).

**Figure 3.**
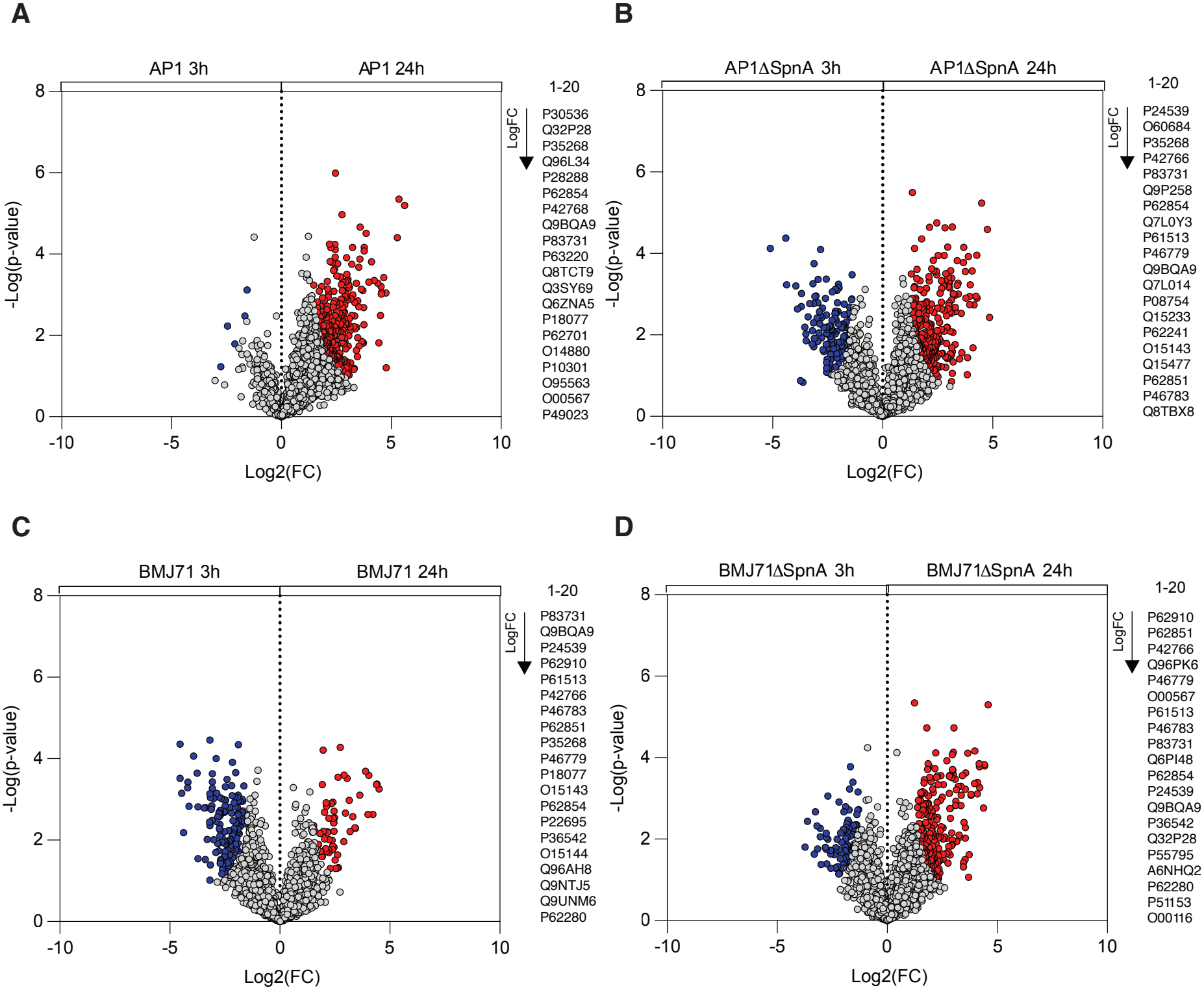
Host proteome remodeling as a response to streptococcal infection. **A)** Volcano plot analysis of AP1 infected THP-1 derived macrophages (hereafter: cells) at 3 h compared to 24 h post-infection. **B)** Volcano plot analysis of AP1ΔSpnA infected cells at 3 h compared to 24 h post-infection. **C)** Volcano plot analysis of BMJ71 infected cells at 3 h compared to 24 h post-infection. **B)** Volcano plot analysis of BMJ71ΔSpnA infected cells at 3 h compared to 24 h post-infection. In all panels the MS data were filtered using a Log2-fold enrichment of > 1 with a *P* value of 0.05 using the Student’s *t* test. The red dots represent proteins with upregulated expression at 24 h, whereas blue dots represent proteins for which the expression is downregulated. Grey dots proteins that did not pass the above-mentioned filtering criteria. For the 24 h timepoint, the 20 most abundant proteins by Log2 fold change (FC) are listed in descending order.

To further investigate the host response, we performed cluster-based analysis on 1,279 host proteins that passed the valid-value filter (at least three valid values in at least one experimental group) and showed significant overall variation across conditions (omnibus ANOVA, q < 0.1). Based on the clustering diagnostics, proteins were grouped into seven clusters (C1-C7) according to their expression profiles (**Supplemental Figure 3**). The heatmap shows the abundance profiles of the individual proteins within each cluster across the different strains and time points, revealing distinct patterns between uninfected and infected cells (**Figure 4A**). To better visualize these patterns, the expression profiles of the proteins within each cluster were summarized across the infection course (**Figure 4B).** Cluster 1 (C1) contained proteins showing a pronounced upregulated response to infection. While these proteins showed relatively little change over time in uninfected control cells, their abundance strongly increased from 3 h to 24 h in cells infected with all *S. pyogenes* strains, indicating a general infection-associated response at 24 h. In contrast, cluster 2 (C2) contained proteins that increased over time in infected control cells but decreased or showed limited changes following infection. Proteins in cluster 4 (C4) and 5 (C5) were further upregulated over time in the uninfected control cells, whereas their abundance levels remained relatively stable in *S. pyogenes* infected cells (**Figure 4A-B)**.

**Figure 4.**
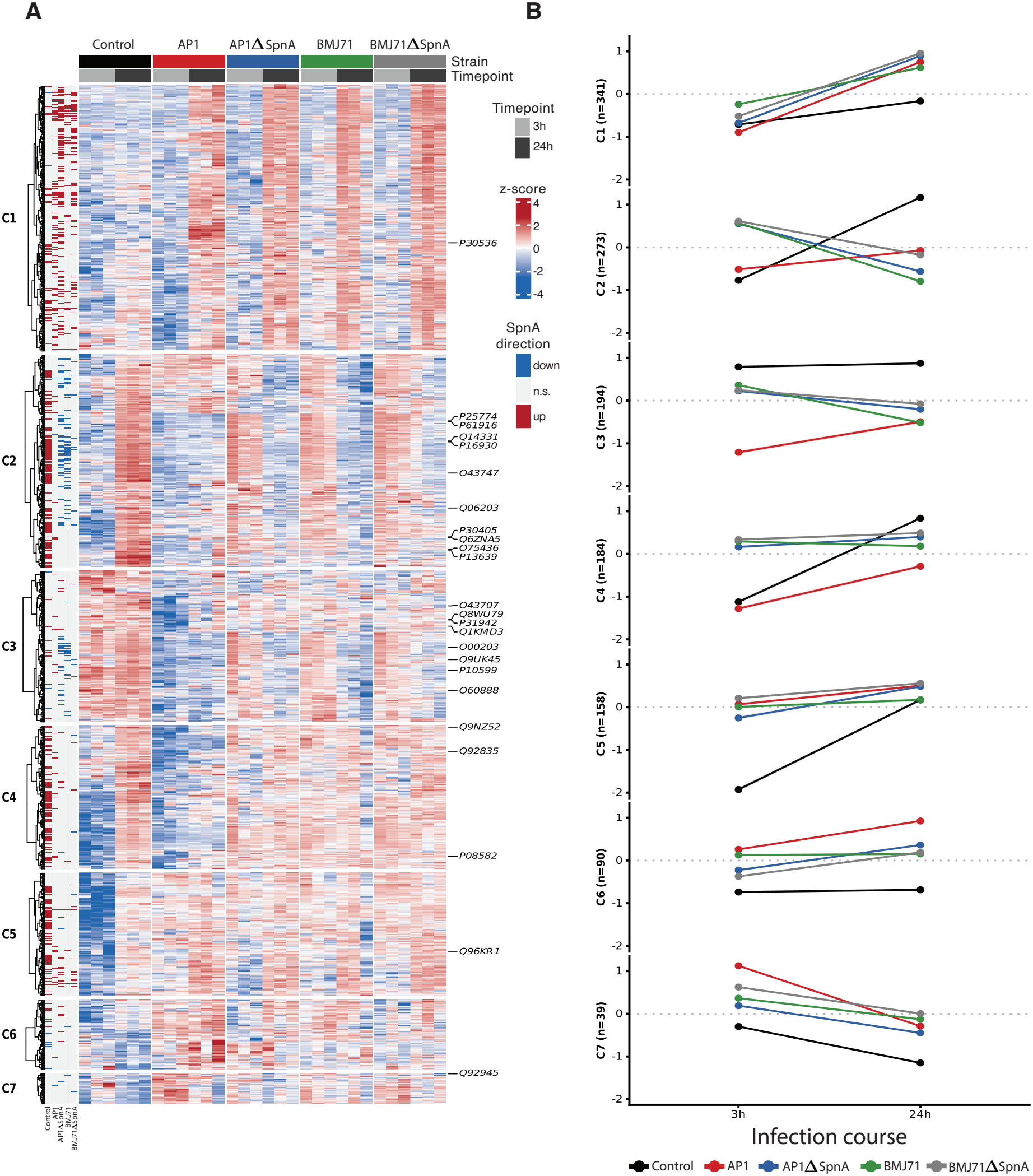
Host proteome response during *S. pyogenes* infection. **A)** Heatmap of 1,279 human proteins with significant abundance variation across the infection panel (one-way ANOVA) in THP-1 macrophages following infection with AP1, AP1ΔSpnA, BMJ71 and BMJ71ΔSpnA at 3 h and 24 h post-infection, together with uninfected control cells. Samples are grouped by strain and time point (columns); proteins were grouped into seven clusters (C1-C7) based on their abundance profiles across the different strains and time points (rows). Protein abundance is represented as z-scores, with red indicating higher and blue indicating lower relative abundance. The strips to the left of the heatmap indicate, for each strain, the direction of change from 3 h to 24 h (red, increased; blue, decreased; white, not significant). Accession labels to the right mark the positions of the SpnA-responsive proteins (Figure 5), 24 of which fall within the 1,279 selected proteins; these are indicated by their UniProt accession numbers. **B)** Temporal abundance profiles of the seven host-proteome clusters (C1-C7) from 3 h to 24 h post-infection for uninfected control cells and cells infected with AP1, AP1ΔSpnA, BMJ71 and BMJ71ΔSpnA. Lines show the cluster mean z-score, and shaded bands show the standard error. Protein abundance is represented as z-scores, showing the changes in relative abundance between 3 h and 24 h for each strain.

We further compared differences in AP1 infected cells to AP1ΔSpnA infected cells at 3 h and 24 h (**Figure 5A**). This analysis identified 27 host proteins with distinct abundance profiles between AP1 and AP1ΔSpnA at 3 h post-infection (**Figure 5B**). Whereas two of the proteins showed lower abundance in response to infection with the AP1ΔSpnA strain compared to AP1, the remaining 25 showed higher abundance. The heatmap of these 27 proteins further shows a clear difference between AP1 and AP1ΔSpnA (**Figure 5A**). Interestingly, several of these proteins are also found in cluster 3 (C3) of the global host proteome analysis (**Figure 4A**), which shows a similar overall pattern: protein abundance remains relatively stable over time in uninfected control cells, while AP1 infection is associated with lower abundance at early time point, a change that is less pronounced in AP1ΔSpnA infected cells.

**Figure 5.**
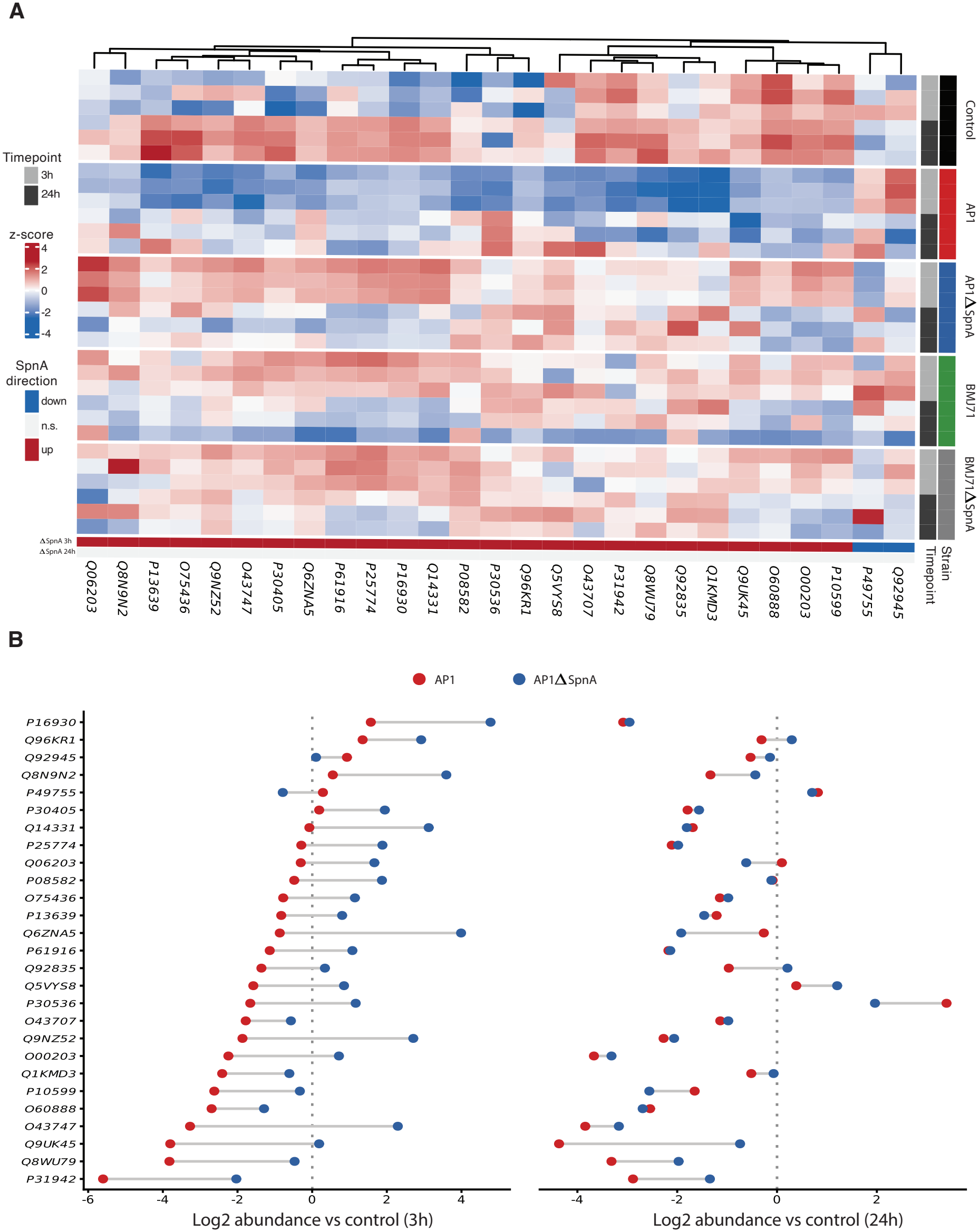
SpnA-dependent differences in the host proteome during AP1 infection. **A)** Heatmap of 27 human proteins identified as differentially abundant between AP1- and AP1ΔSpnA-infected THP-1 macrophages (Welch t-test within each time point; all 27 significant at 3 h). Protein abundance profiles are shown for uninfected control cells and cells infected with AP1, AP1ΔSpnA, BMJ71, and BMJ71ΔSpnA at 3 h and 24 h post-infection. Protein abundance is represented as z-scores, with red indicating higher and blue indicating lower relative abundance. The strips to the right indicate the direction of the SpnA effect (AP1ΔSpnA - AP1) at 3 h and at 24 h (red, higher in the knockout; blue, lower in the knockout). Proteins are indicated by their UniProt accession numbers. **B)** Comparison of the 27 host proteins between AP1 and AP1ΔSpnA at 3 h and 24 h post-infection. Log2 protein abundance relative to the uninfected control is shown for AP1 and AP1ΔSpnA, with each pair of dots representing the same protein; the dotted line at zero marks the uninfected control baseline.

### SpnA triggers MyD88 dependent NF-κB activation

Based on our AP-MS data, which demonstrated a possible role of SpnA in interfering with multiple hosts signaling pathways (**Figure 1, Supplemental Figure 1, Supplemental Tables 2-3**), we hypothesized that SpnA may modulate host inflammatory responses during infection. Our prior study has demonstrated that SIC can activate NF-κB signaling through TLR2 and CD14 on THP-1 cells (46). To investigate whether SpnA plays a similar role, we tested its ability to induce NF-κB activation in THP-1 cells.

We stimulated THP-1 NF-κB reporter cells with the AP1, AP1ΔSpnA, BMJ71, and BMJ71ΔSpnA strains. The stimulation of THP-1 reporter cells with AP1, AP1ΔSpnA, and BMJ71 resulted in significant NF-κB activation compared to untreated controls (**Figures 6A-B**). Among these, AP1 induced the highest activation, while deletion of SpnA was associated with significantly reduced activation (**Figure 6A**). BMJ71-mediated stimulation likewise activated NF-κB (**Figure 6B**), reaching similar levels as AP1ΔSpnA, whereas BMJ71ΔSpnA failed to induce significant activation, showing no difference from controls (**Figure 6B**). These findings indicate a critical role for SpnA in modulating host NF-κB signaling. To confirm the involvement of myeloid differentiation primary response protein 88 (MyD88) dependent pathways, linking activation of certain TLRs to the canonical NF-κB signaling cascade, we repeated these stimulations using THP-1 MyD88 knockout NF-κB reporter cells. In MYD88 knockout cells, none of the strains induced NF-κB activation (**Figure 6A-B**), and responses did not differ from untreated THP-1 MyD88 knockout NF-κB reporter controls. A significant difference was observed between wild-type THP-1 NF-κB reporter cells and MyD88 knockout NF-κB reporter cells upon stimulation with bacteria, except for BMJ71ΔSpnA, which showed only a minor difference (**Figure 6B**). These findings demonstrate that SpnA mediated NF-κB activation in human monocytic cells requires the canonical MyD88 adaptor, suggesting recognition by PRRs, such as TLRs.

**Figure 6.**
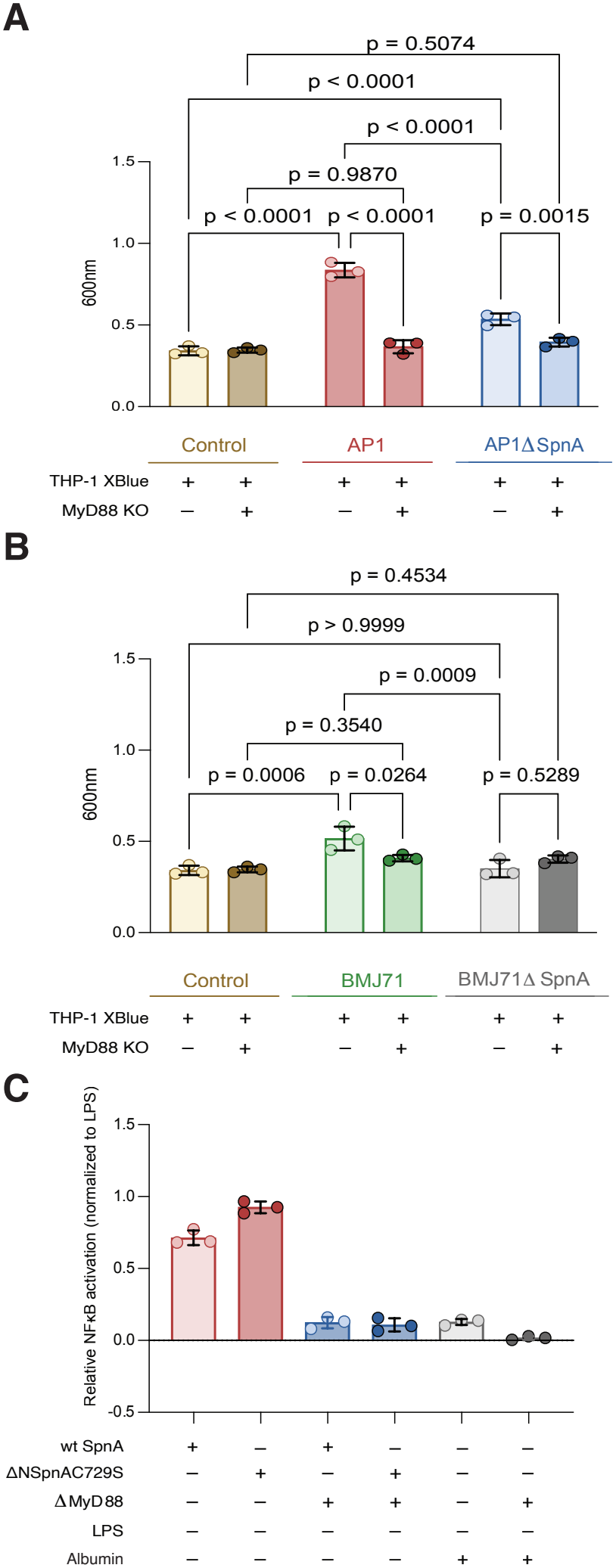
NF-κB activation in THP-1 XBlue cells following stimulation with *S. pyogenes* strains and recombinant SpnA proteins. **A)** NF-κB activation in THP-1 XBlue CD14+ cells and THP-1 XBlue MyD88 knockout cells following stimulation with bacterial pellets from the *S. pyogenes* AP1 and AP1ΔSpnA strains. **B)** NF-κB activation in THP-1 XBlue CD14+ cells and THP-1 XBlue MyD88 knockout cells following stimulation with bacterial pellets from the *S. pyogenes* BMJ71 and BMJ71ΔSpnA strains. In panels **A)** and **B)**, untreated THP-1 XBlue CD14+ cells and untreated THP-1 XBlue MyD88 knockout cells served as negative controls. **C)** NF-κB activation in THP-1 XBlue CD14+ cells and THP-1 XBlue MyD88 knockout cells following stimulation with recombinant WT SpnA, ΔNSpnAC729S and bovine serum albumin (BSA) as a negative protein control. Responses were normalized to the NF-κB activation induced by 100 ng/ml LPS (**Supplemental Figure 4**). Panels **A)**, **B)** and **C)** represent three independent biological replicates, each measured in technical triplicate (n = 3). Values are presented as mean ± SD. Statistical significance for panels **A)** and **B)** was assessed using two-way ANOVA followed by Holm-Šídák’s multiple comparisons test. No statistical testing was performed for panel **C)**. Adjusted p-values are indicated in panels **A)** and **B)**.

To further validate the role of SpnA in NF-κB pathway activation, we repeated the assay with wt SpnA and ΔNSpnAC729S mutant, with prior endotoxin removal. Prior to assays using purified SpnA (as opposed to intact bacteria), different ranges of LPS concentrations were tested to determine which LPS amount caused a consistent and robust NF-κB activation in our reporter system (**Supplemental Figure 4**). Based on these tests, we used 100 ng/ml as our normalization standard for all subsequent assays. Both SpnA constructs were used to stimulate THP-1 NF-κB reporter cells and MyD88 knockout NF-κB reporter cells. All samples were run in parallel with BSA as a negative control. By normalizing the NF-κB activation driven by SpnA and BSA to the activation induced by LPS (100ng/ml), we were able to exclude any effects from leftover endotoxin in the samples. Our results showed that SpnA induces significantly increased NF-κB activation in THP-1 cells (**Figure 6C**). Surprisingly, the ΔNSpnAC729S mutant induced a stronger NF-κB response than wt SpnA. In MyD88 knockout NF-κB reporter cells, none of the SpnA constructs stimulated NF-κB activation, indicating that the signaling is MyD88 dependent.

## DISCUSSION

SpnA is a multifunctional virulence factor with established roles in NET degradation (28), in recruitment of IdeS to the bacterial surface to promote IgG-degradation (36) and in complement evasion (51). Here, we further characterize the role of SpnA in host-pathogen interactions by defining its host cell interactome and its contribution to intracellular bacterial persistence, host proteome remodeling and MyD88-dependent NF-κB activation.

The specific interaction of SpnA with proteins involved in the pathways identified in our AP-MS analysis is directly relevant to *S. pyogenes* pathogenesis at multiple levels. In line with previous findings suggesting that SpnA-mediated virulence cannot be fully explained by its nuclease activity and that additional functions may reside in the N-terminal region (35), we identified a distinct N-terminal-specific host interactome. However, a substantial core interactome was shared between wt SpnA and ΔNSpnAC729S, indicating that host interactions are not restricted to the N-terminal region. Several bacterial pathogens are known to manipulate neutrophil degranulation, including *S. pyogenes*, whose family of M proteins redirect neutrophil granule release to the extracellular milieu rather than the phagosome, promoting tissue damage while enabling bacterial survival (52). Fcγ receptor-mediated phagocytosis and actin cytoskeletal dynamics are both essential for *S. pyogenes* engulfment and elimination by cells of the innate immune system (53), and *S. pyogenes* actively evades these processes through M protein-mediated complement resistance and surface hyaluronic acid capsule formation (54). GTPase signaling controls the cytoskeletal remodeling required for phagocytic cup formation, a process impaired during *S. pyogenes* infection (55). Endocytic processes are relevant given that *S. pyogenes* SLO and NADase specifically block phagolysosomal maturation to enable intracellular survival (56). Cellular stress and metabolic processes were also represented in the SpnA interactomes, which is interesting considering the emerging role of ER stress and metabolic adaptation during streptococcal infection (42). Finally, VEGF stimulates xenophagy and lysosomal activity, leading to more efficient elimination of intracellular *S. pyogenes* (57), while *S. pyogenes*-mediated mitochondrial damage, relevant to the enrichment of carboxylic acid metabolic processes, has previously been reported (58). To investigate these host-pathogen interactions *in vitro*, we used the human monocytic THP-1 cell line, which allows both monocytes and macrophage-like cells to be studied within a similar experimental system. Upon PMA differentiation, THP-1 cells acquire macrophage-like characteristics, including phagocytic activity and cytokine secretion (59). This model has previously been used to study several aspects of *S. pyogenes* infection, including inflammasome activation (11), lysosomal dysfunction and intracellular survival (4), as well as macrophage responses to bacterial components (5). Here, THP-1 monocytes were used to investigate the SpnA host cell interactome, while THP-1-derived macrophages provided a phagocytic model to investigate the host response and intracellular bacterial persistence during *S. pyogenes* infection.

Although *S. pyogenes* is primarily considered as an extracellular pathogen, viable bacteria have previously been recovered from phagocytic cells, and intracellular persistence has been suggested to provide a protected niche during infection (16). In our model, viable *S. pyogenes* bacteria were recovered from THP-1-derived macrophages up to 24 h post-infection, associated with a marked increase in bacterial protein abundance. The detection of an increasing number and abundance of bacterial proteins at the later time point further indicates that the intracellular bacteria remain metabolically active. Intracellular survival was observed for all strains, demonstrating that SpnA is not required for this phenotype. However, both SpnA-deficient strains showed lower overall bacterial protein abundance, and significantly fewer viable bacteria were recovered compared with their respective wt strains at 24 h. These findings identify SpnA as an important contributor to intracellular persistence rather than an essential determinant. This is consistent with the multifactorial nature of *S. pyogenes*, where additional virulence factors, including the family of M proteins, SLO and NADase, have previously been implicated in intracellular trafficking and escape from host-mediated killing.

In parallel with the bacterial response, *S. pyogenes* infection resulted in extensive remodeling of the THP-1 proteome. The host response was highly dynamic, with distinct clusters of proteins changing in abundance over the course of infection. Comparison of AP1 and AP1ΔSpnA identified a smaller group of host proteins with SpnA-associated differences predominantly at the early time point, while these differences were largely reduced at 24 h. This suggests that SpnA contributes particularly to the early host response rather than being the main driver of the extensive proteome remodeling observed later during infection. Several processes represented in the SpnA interactome, including cytoskeletal regulation, intracellular trafficking, cellular stress and metabolism, are also relevant to the cellular response to intracellular bacteria. While our data do not establish a direct connection between individual SpnA interactions and the observed proteome changes, their overlap identifies possible mechanisms through which SpnA may contribute to the host response and intracellular persistence.

A further functional link between SpnA and the host response was demonstrated by NF-κB activation. NF-κB is a central regulator of inflammatory responses downstream of pattern-recognition receptors and is activated during *S. pyogenes* infection by several bacterial components. We have previously demonstrated that the streptococcal protein SIC activates NF-κB through TLR2 and CD14 (46). Here, deletion of SpnA reduced NF-κB activation induced by *S. pyogenes*, while purified, endotoxin-removed SpnA was sufficient to induce NF-κB activation. This response was abolished in MyD88-deficient cells, demonstrating that SpnA-mediated NF-κB activation requires MyD88-dependent signaling. The stronger response observed for ΔNSpnAC729S compared with wt SpnA further indicates that the N-terminal region is not required for this activity. The receptor responsible for SpnA recognition remains unknown, and its identification will be required to determine how SpnA engages MyD88-dependent signaling.

Taken together, our findings expand the known functions of SpnA beyond its established role as a streptococcal nuclease, providing new possible mechanisms through which SpnA contributes to *S. pyogenes* pathogenesis.

## DATA AVAILABILITY

The proteomics data have been deposited to the ProteomeXchange consortium via the MassIVE partner repository (https://massive.ucsd.edu/) with the dataset identifier PXD089290.

## ACKNOWLEDGEMENTS

Support from the Swedish National Infrastructure for Biological Mass Spectrometry (BioMS) and the SciLifeLab, Integrated Structural Biology (ISB) platform, is gratefully acknowledged. We acknowledge Protein Production Sweden (PPS) for providing facilities and experimental support. PPS is funded by the Swedish Research Council as a national research infrastructure. Support from Paul and Caroline Sverdrup is gratefully acknowledged. This work was supported by grants from the Swedish Research Council (2022–03860), the Royal Physiographic Society in Lund, Stiftelsen Clas Groschinskys Minnesfond, and the Foundations of Åke Wiberg and Crafoord to LJH as well as the Foundation of Alfred Österlund to LJH and AN.

## AUTHOR CONTRIBUTIONS

S.P., A.N. and L.J.H. conceptualized the study. The methodology was jointly designed by S.P., A.N., and L.J.H. Laboratory experiments and data collection were performed by S.P., A.N., and L.J.H. Data analysis and interpretation were conducted by S.P., A.N., E.E. and L.J.H. Figures were prepared by S.P., A.N., E.E. and L.J.H. L.J.H. supervised the work, with input from A.N., I-M. F. and L.B., and secured funding for the study. S.P. and L.J.H. prepared the original manuscript draft, with critical input from A.N., I-M.F., and L.B. All authors reviewed and approved the final version of the manuscript.

## SUPPLEMENTAL FIGURES AND FIGURE LEGENDS

**Supplemental Figure 1.**
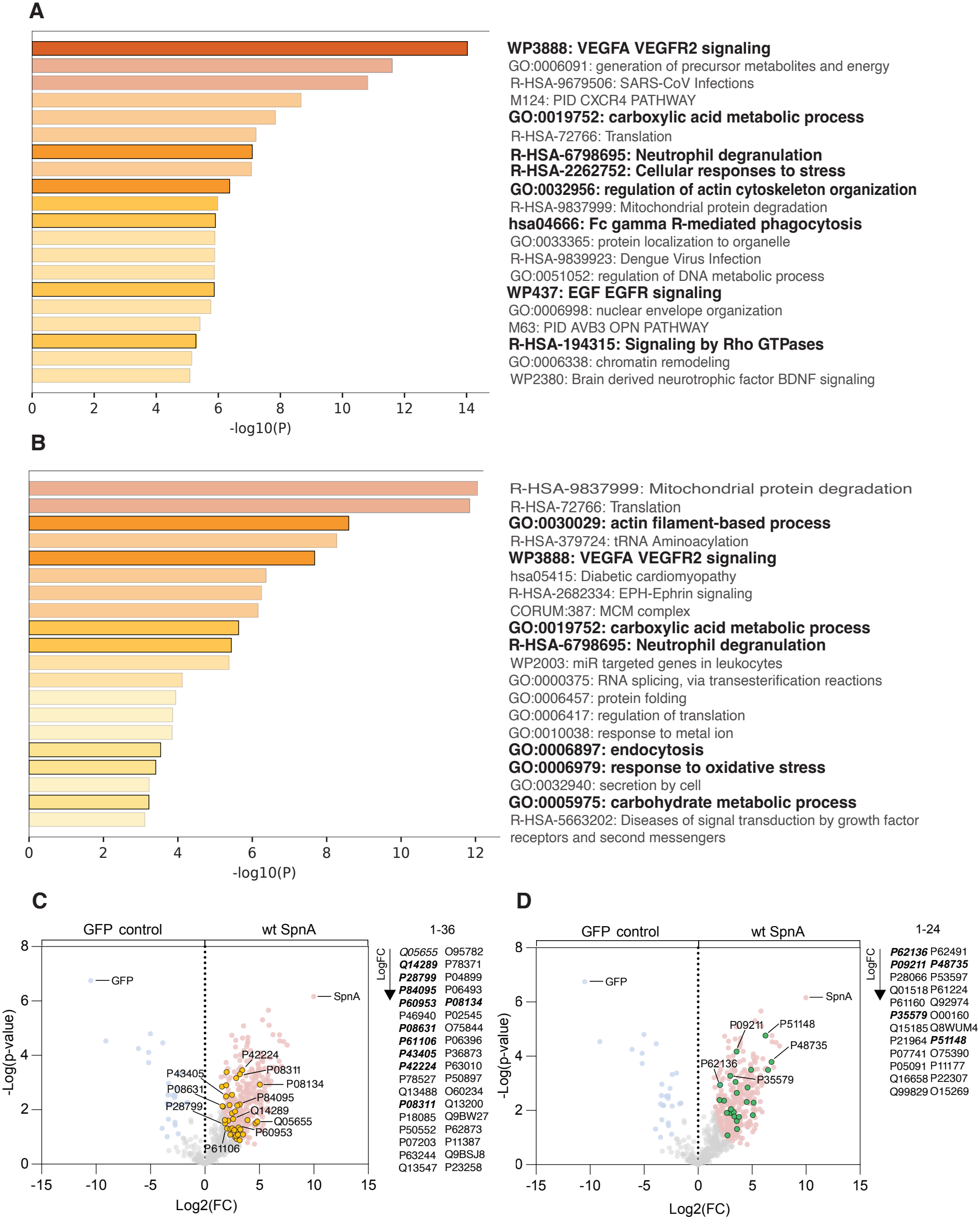
Metascape analysis of SpnA interactomes. **A)** Metascape (37) analysis of N-terminal interactome. **B)** Metascape analysis of core proteome interactome. Enriched pathways relevant for *S. pyogenes* pathogenesis based on previously published studies are indicated in bold font. **C)** The same volcano plot analysis of wt SpnA with sfGFP as depicted in **Figure 1A**, with individual proteins of interest from the Metascape pathway analysis interacting with the SpnA N-terminal domain indicated. **D)** The same volcano plot analysis of wt SpnA with sfGFP as depicted in **Figure 1A**, with individual proteins of interest from the Metascape pathway analysis interacting with the SpnA core domain indicated. The 36 and 24 most abundant proteins, respectively, as assessed by Log2 fold change (FC) are listed in descending order. A more detailed analysis of the highlighted and listed proteins is present in **Supplemental Tables 2 and 3**.

**Supplemental Figure 2.**
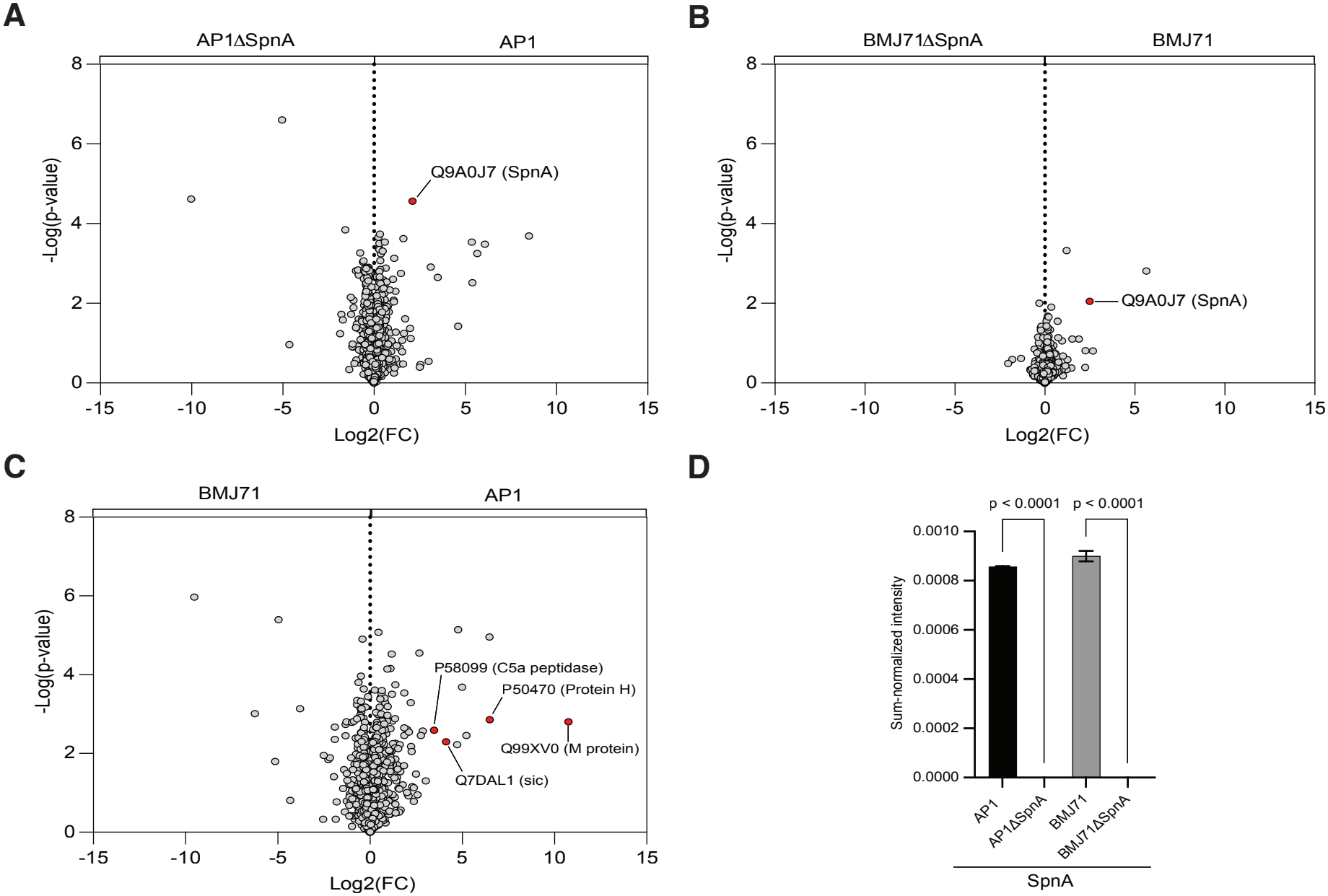
Expression of SpnA and *mga* regulon proteins in *S. pyogenes* strains AP1, AP1ΔSpnA, BMJ71, and BMJ71ΔSpnA. **A)** Volcano plot analysis of AP1ΔSpnA against AP1. **B)** Volcano plot analysis of BMJ71ΔSpnA against BMJ71. **C)** Volcano plot analysis of BMJ71 against AP1. In panels **A)** to **C)** the MS data were filtered using a Log2-fold enrichment of > 1 with a *P* value of 0.05 using the Student’s *t* test. The red dots highlight SpnA and proteins of the *mga*-regulon, and the grey dots other quantified proteins. **D)** Boxplots demonstrating the absence of SpnA in the AP1ΔSpnA and BMJ71ΔSpnA mutants as compared to the respective wt strains.

**Supplemental Figure 3.**
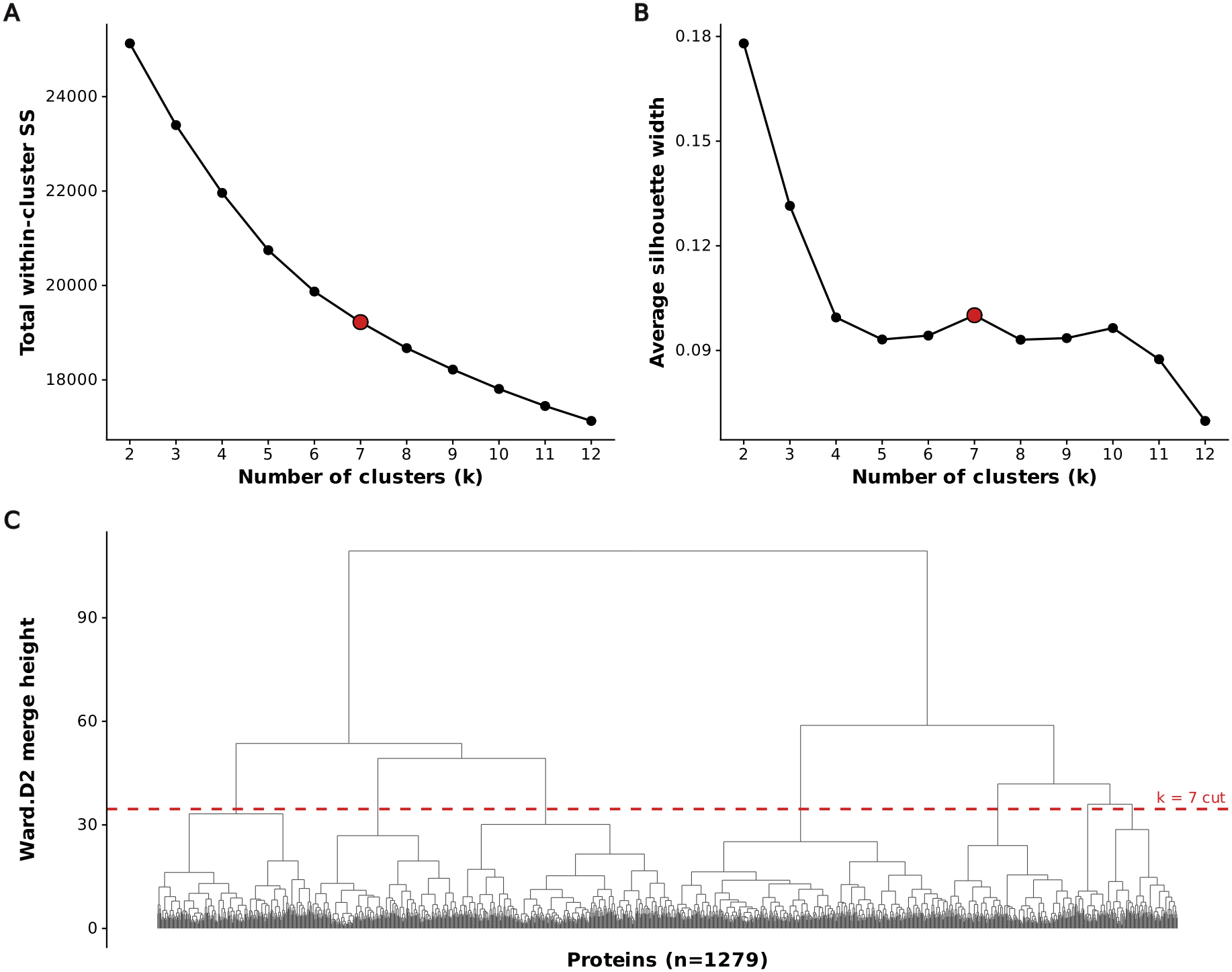
Clustering diagnostics of the host proteome. **A)** Elbow plot showing the total within-cluster sum of squares (SS) for different numbers of clusters (k = 2-12). **B)** Average silhouette width for the different numbers of clusters tested. In panels A) and B), the selected number of seven clusters (k = 7) is highlighted in red. **C)** Hierarchical clustering dendrogram of the 1,279 host proteins using the Ward.D2 method. The red dashed line indicates the cut used to divide the proteins into seven clusters (C1-C7) used for the host proteome analysis in **Figure 4**.

**Supplemental Figure 4.**
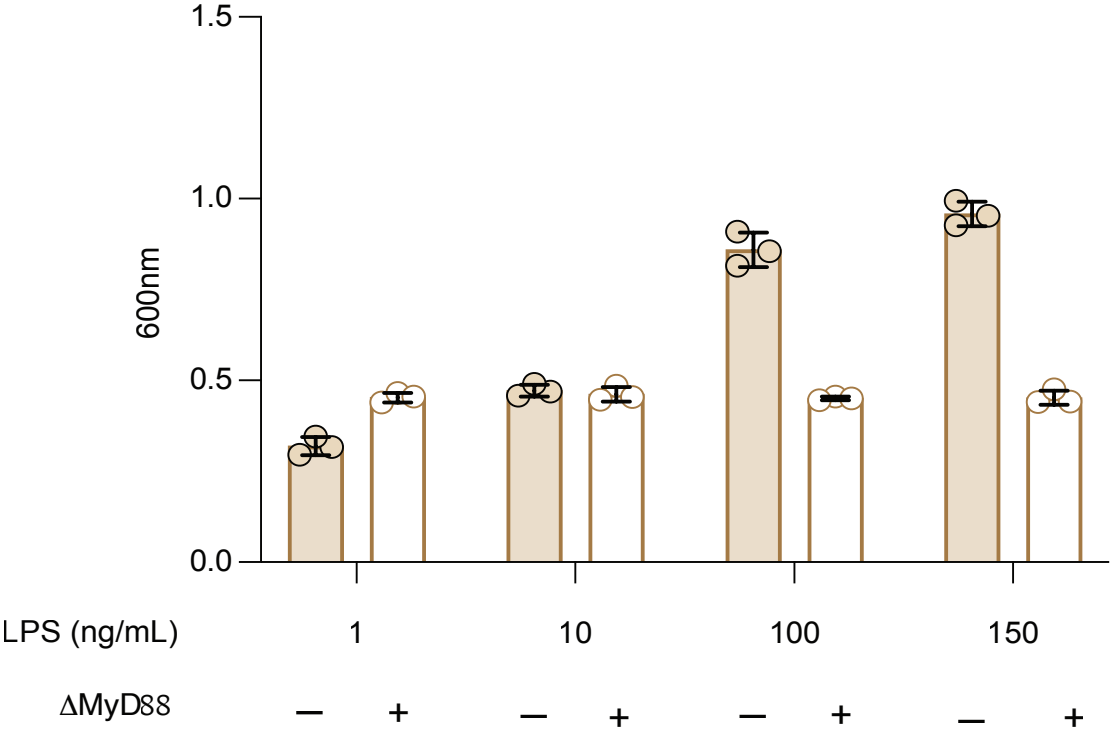
LPS dose-response assay in THP-1 XBlue cells. THP-1 XBlue CD14+ cells (left bars) and THP-1 XBlue MyD88 knockout cells (right bars) were stimulated with increasing concentrations of lipopolysaccharide (LPS; 1, 10, 100 and 150 ng/ml). NF-κB activation was quantified by measuring absorbance at 600 nm (OD₆₀₀) following 18 h of stimulation and 4 h of QUANTI-Blue™ incubation. The NF-κB response induced by 100 ng/ml LPS was used to normalize recombinant SpnA-induced NF-κB activation shown in Figure 6C. Experiments were performed using three independent biological replicates, each measured in six technical replicates. Technical replicates were averaged to obtain one value per biological replicate (n = 3).

## SUPPLEMENTAL TABLES

**Supplemental Table 1.**
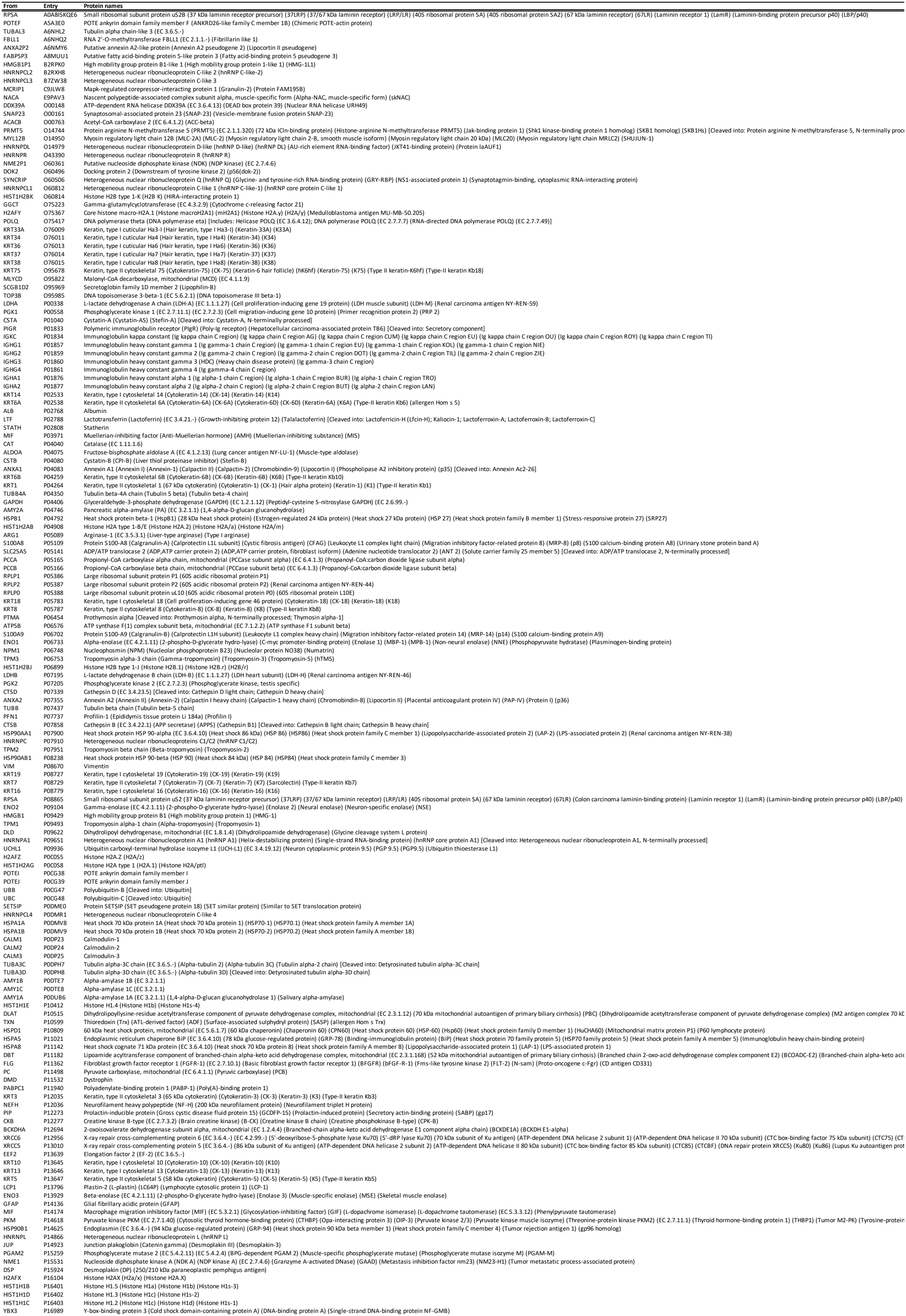
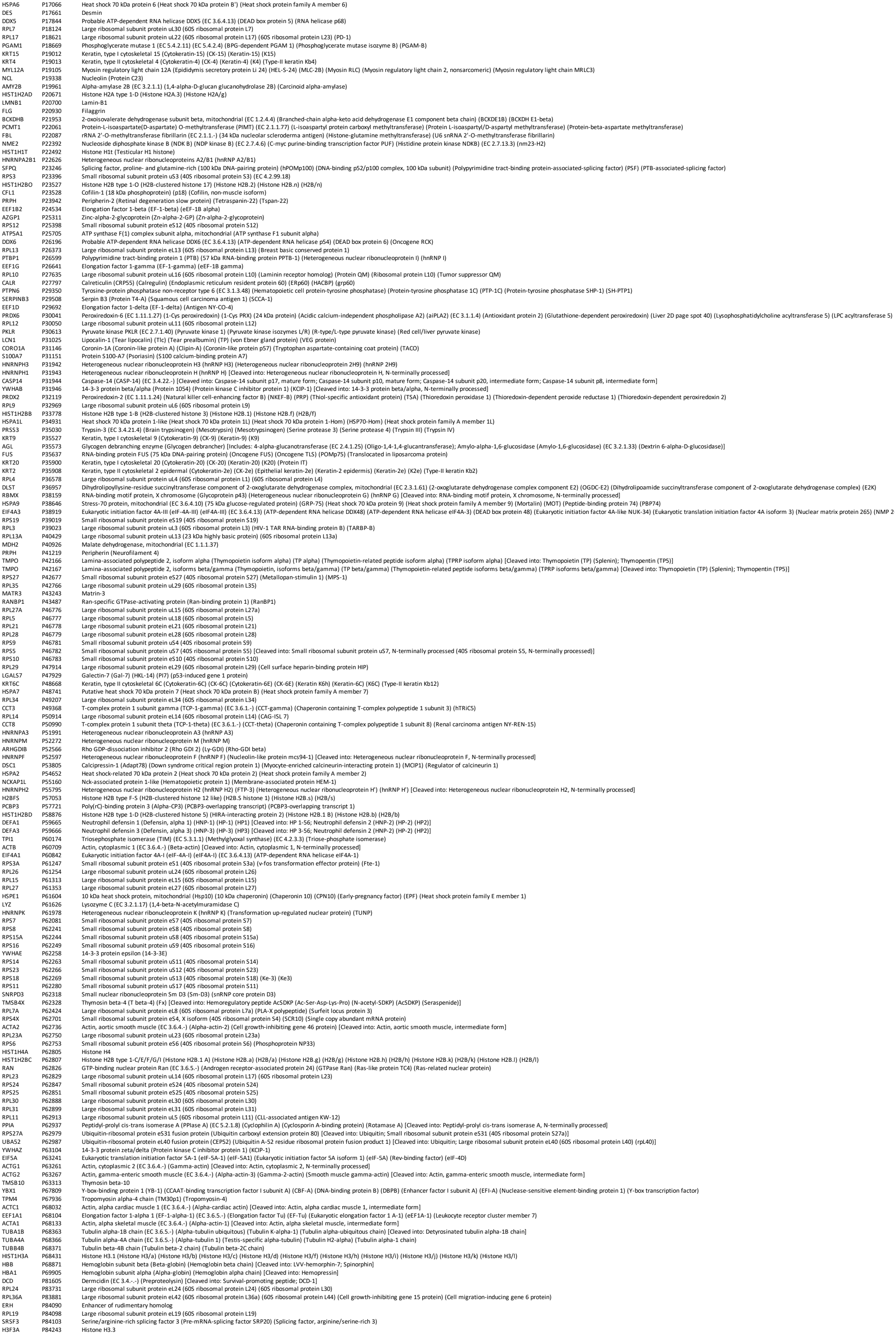
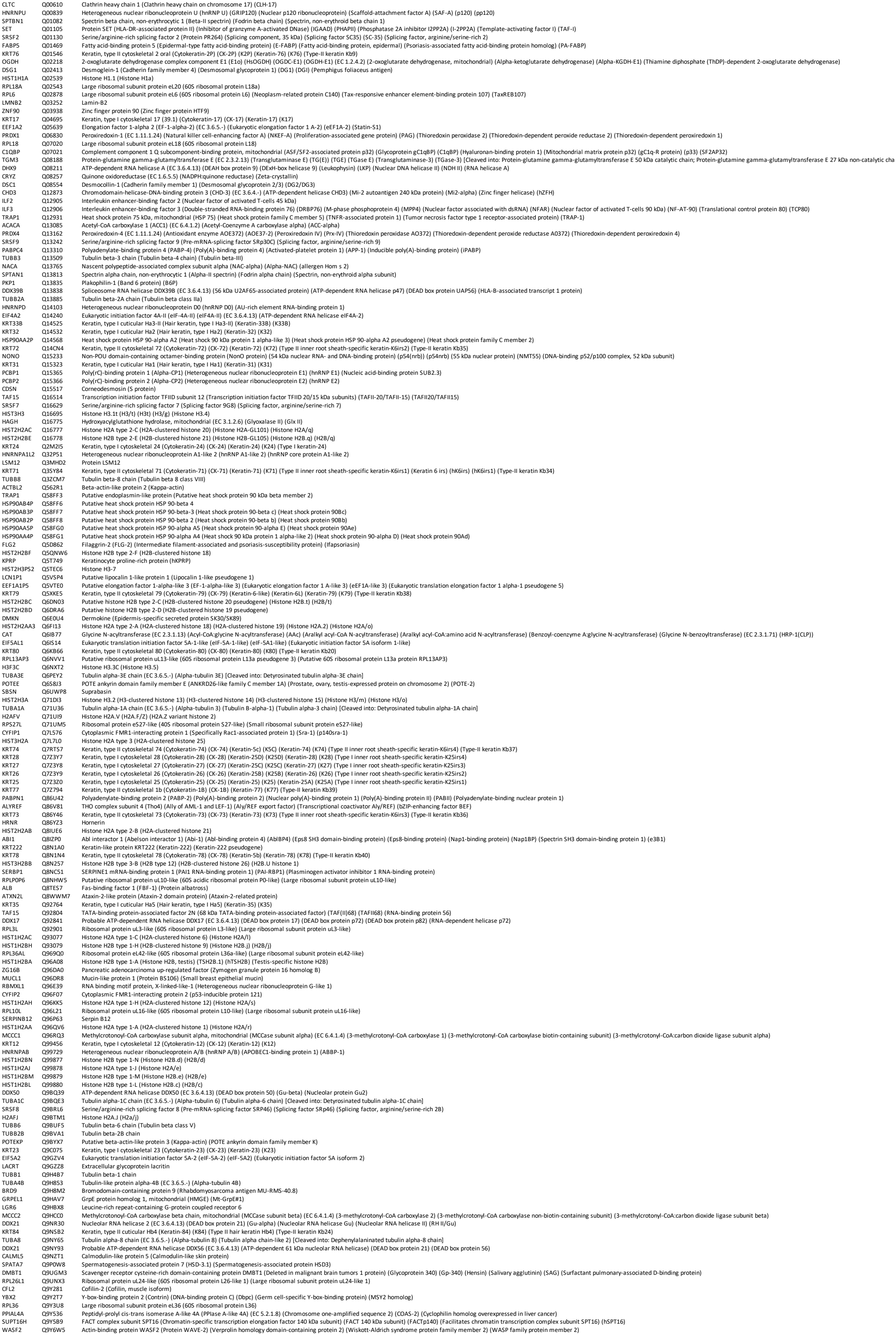
**Human CRAPome proteins** used in this study to filter the wt SpnA and ΔNSpnAC729S interactomes in **Figure 1C**.

**Supplemental Table 2.**
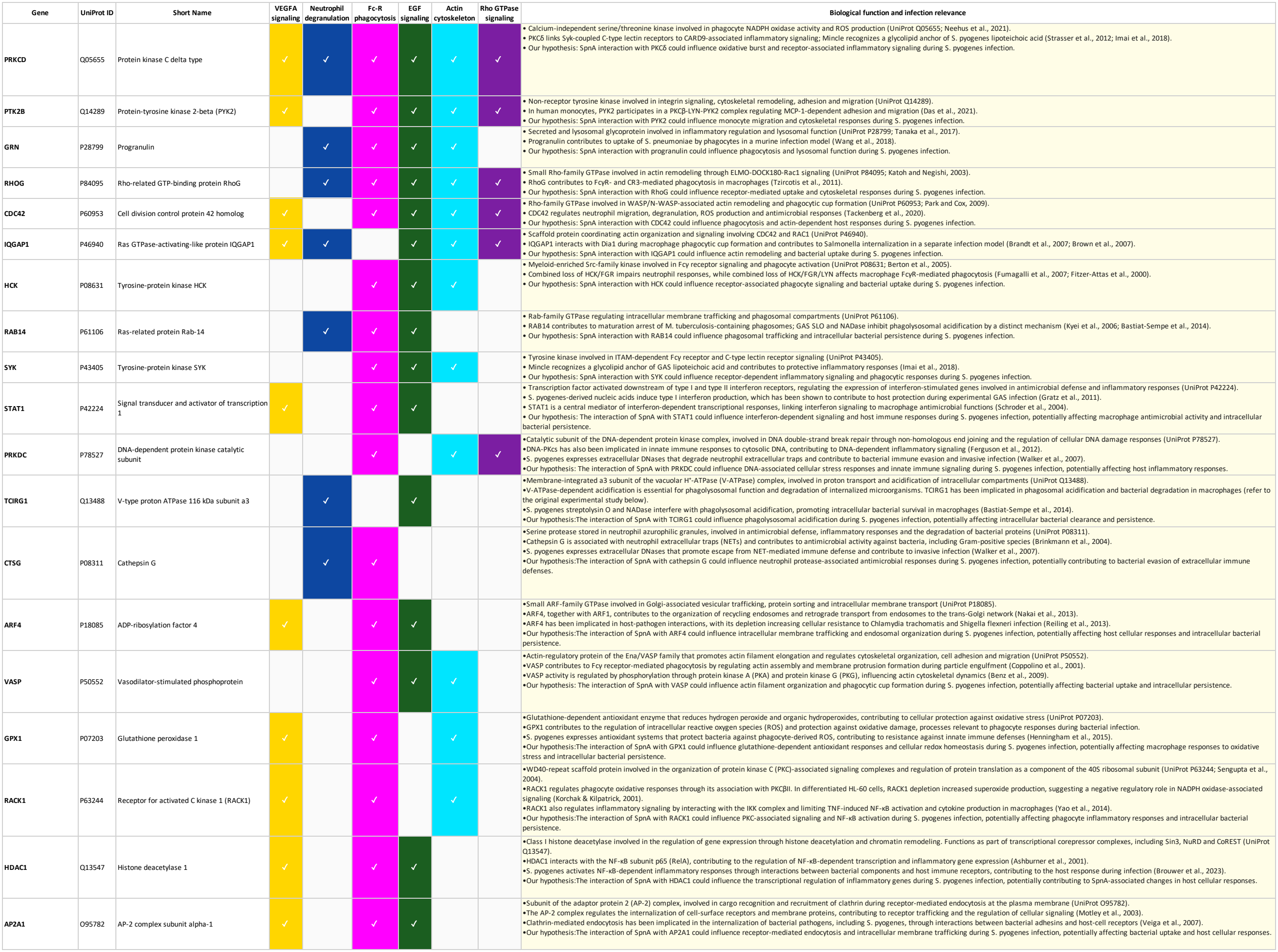
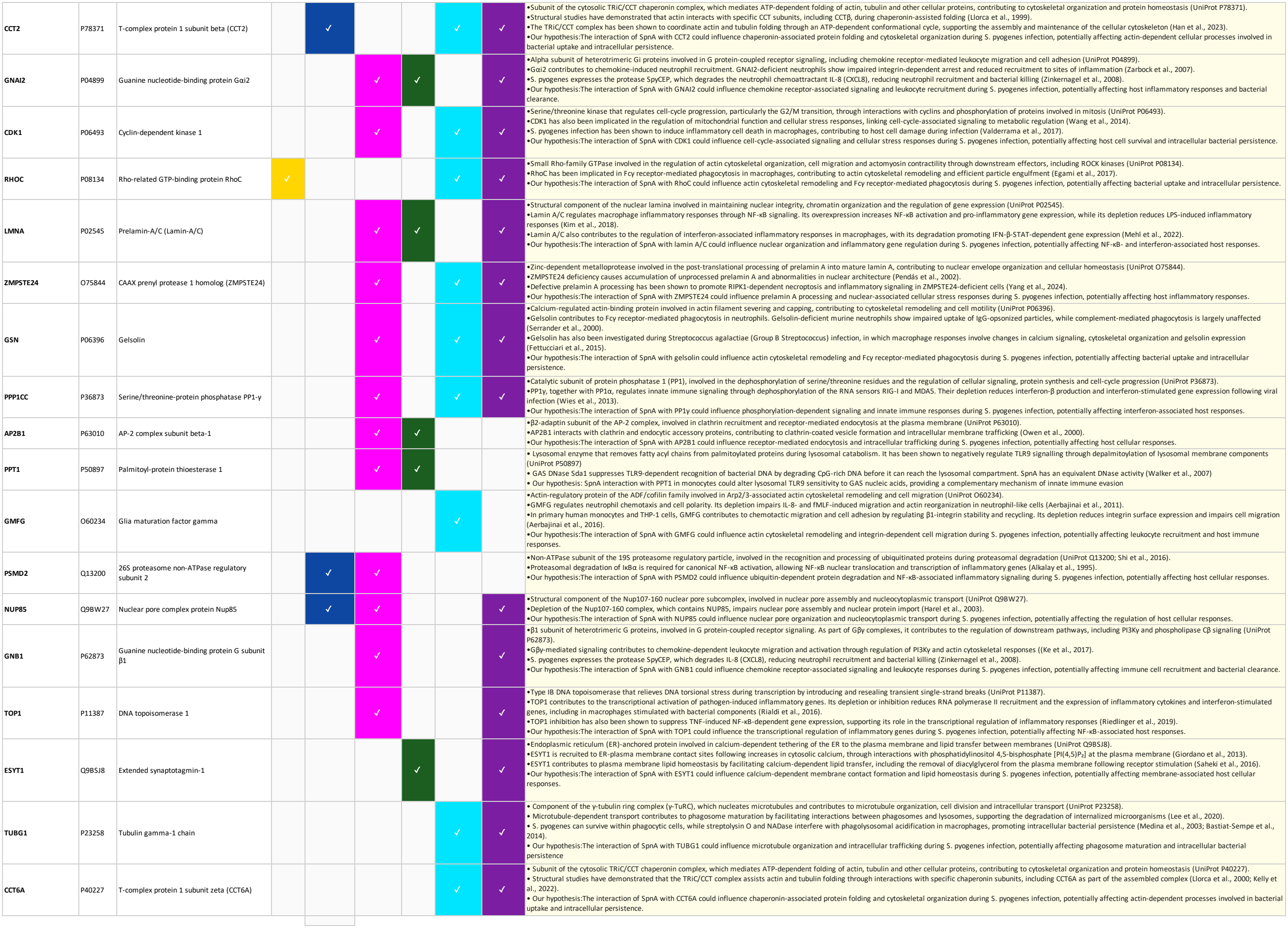
**The 37 most relevant proteins associated with SpnA N-terminal region interactome** as determined by Metascape analysis with references to relevant publications in relation to streptococcal pathogenesis.

**Supplemental Table 3.**
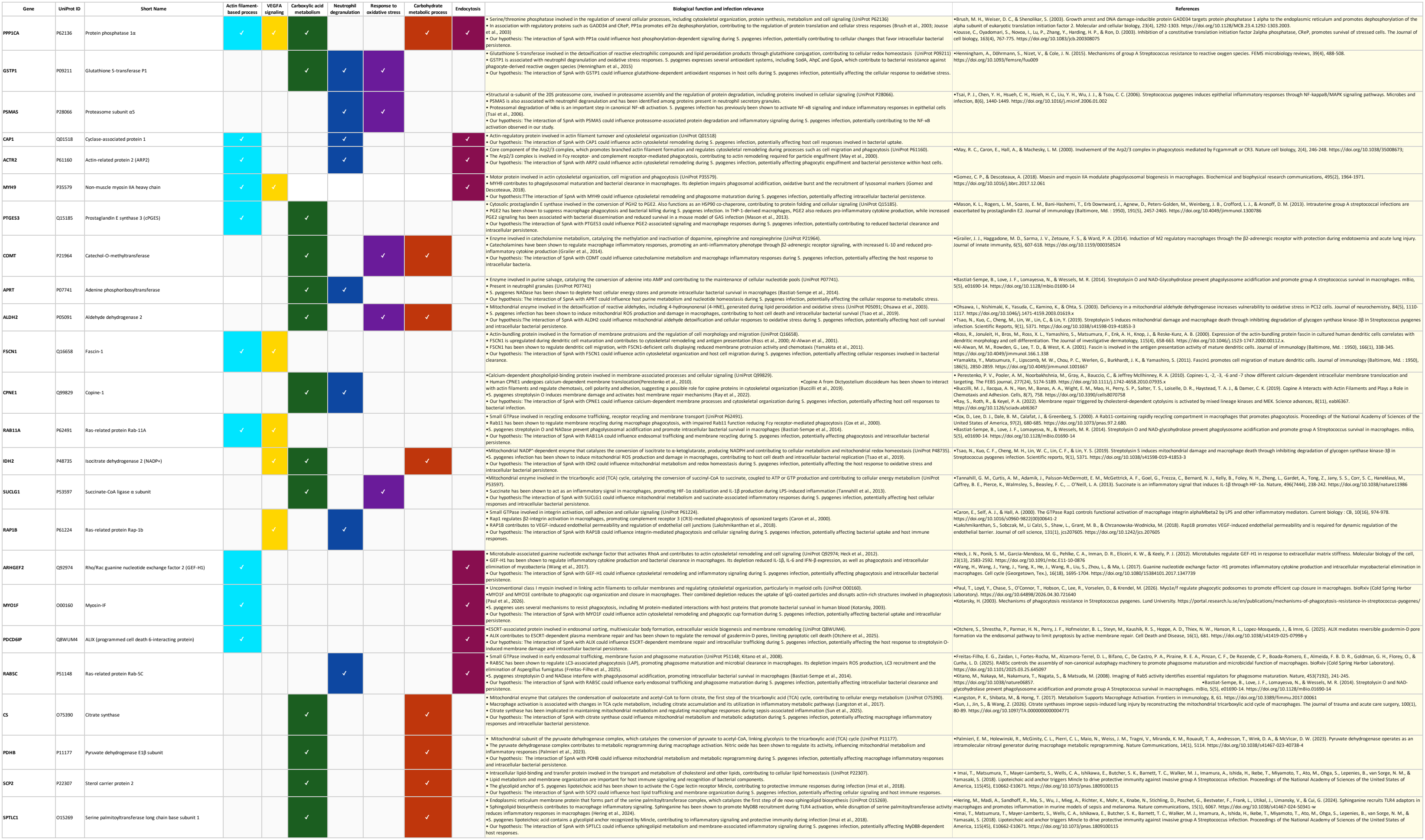
**The 24 most relevant proteins associated with SpnA core interactome** as determined by Metascape analysis with references to relevant publications in relation to streptococcal pathogenesis.

